# Aromatic residue identity encodes context-dependent miscibility within biomolecular condensates

**DOI:** 10.64898/2026.12.08.772324

**Authors:** Snigdha Maiti, Swarnendu Tripathi, David W. Baggett, Richard W. Kriwacki

## Abstract

Biomolecular condensates often coexist within cells while maintaining distinct molecular compositions, yet the sequence determinants governing selective biomolecular partitioning remain incompletely understood. Here, we analyzed pairwise colocalization of 14 condensate-forming, fusion oncoprotein-derived intrinsically disordered regions (IDRs) in cells. Although similar physicochemical features associated with condensate-forming propensity broadly reflected IDR colocalization, a key exception revealed sequence specificity: a phenylalanine (F)-rich and a tyrosine (Y)-rich IDR were immiscible despite comparable physicochemical properties. Systematic mutagenesis revealed that phenylalanine and tyrosine are not interchangeable determinants of condensate organization. Replacing phenylalanine with tyrosine progressively in the F-rich IDR altered condensate morphology and heterotypic compatibility, whereas reciprocal substitutions in the Y-rich IDR produced substantially weaker effects, revealing an asymmetric contribution of aromatic chemistry. Evolutionary and physicochemical analyses revealed that aromatic identity operates within sequence-context-dependent interaction networks. Together, our findings demonstrate that aromatic residue identity encodes interaction grammars that govern protein miscibility within condensates and selective cellular organization.

## Introduction

Biomolecular condensates are membrane-less compartments within cells that dynamically assemble select proteins and nucleic acids through phase separation (PS)^1–3^. Intrinsically disordered regions (IDRs) often drive formation of condensates (also referred to as puncta) and determine their physical properties and compositions through multivalent interactions^4–8^. Distinct biomolecular condensates coexist within cells, selectively recruiting or excluding specific proteins and supporting different biological processes^9–12^. Emerging evidence indicates that IDRs influence not only whether proteins condense, but also where they localize and which partners they assemble with^13–16^. Recent work using the protein language model ProtGPS demonstrated that condensate-specific protein localization can be predicted directly from sequence information^17^. Analyses of the human IDRome further link evolutionarily conserved molecular features within IDRs to their functions and localization across different condensates^18^. These findings highlight that IDR sequence shapes condensate composition and protein miscibility, thereby influencing biological activity^14,16,19–23^. A key unresolved question is the extent to which amino acid sequence alone encodes the ability of certain IDRs to colocalize within condensates.

Compatibility within condensates reflects the balance between homotypic and heterotypic protein interactions: favorable heterotypic interactions promote co-condensation, whereas stronger homotypic interactions drive demixing and multiphase organization. Recent work by Pei et al. identified broad compositional features that influence IDR miscibility across 378 pairwise IDR combinations^24^. This work establishes that global composition biases mixing behavior, and positions aromatic residues as particularly important determinants of condensate colocalization. The aromatic amino acids tyrosine (Y), phenylalanine (F), and tryptophan (W) stabilize condensates through π-π interactions, cation-π contacts with arginine, and sp²-π interactions involving peptide bonds^25^. These residues function as molecular “stickers,” driving multivalent interactions that promote PS^26^. Several studies establish that Y and F differentially regulate the homotypic phase behavior of individual IDRs^4,5,26–29^. However, how Y and F regulate heterotypic interactions and protein miscibility within condensates remains unclear, with their effects likely shaped by local sequence context and interaction networks. Thus, their roles in condensate miscibility within native IDRs remain unresolved.

Here, we address this question using pairwise colocalization assays of 14 condensate-forming IDRs in living cells. Hydrophobic, aromatic-rich IDRs generally colocalized, while charge-enriched IDRs remained segregated, consistent with known compositional trends^24^. However, global similarity of physicochemical features associated with condensate formation did not reliably capture pairwise compatibility. Two IDRs with nearly identical physicochemical feature profiles, one enriched in phenylalanine residues (F-rich IDR) and another enriched in tyrosine residues (Y-rich IDR), were mutually immiscible, yet each colocalized with a third IDR displaying mixed aromatic residue composition (enriched in both phenylalanine and tyrosine residues, FY-rich IDR). These observations led us to hypothesize that aromatic residue identity, not just generalized aromatic content alone, influences IDR miscibility within condensates.

To test this directly, we performed reciprocal aromatic residue substitutions within the F-rich and Y-rich IDRs and examined the condensate miscibility of IDRs with different F and Y blends. Progressive substitution of phenylalanine with tyrosine in the F-rich IDR produced monotonic changes in condensate morphology and a corresponding monotonic increase in colocalization with the Y-rich IDR. In contrast, reciprocal substitution of tyrosine with phenylalanine in the Y-rich IDR resulted in only modest, non-monotonic changes in both condensate morphology and colocalization behavior. Phenylalanine thus acts as a dominant specificity determinant in the F-rich IDR, whereas Y-rich IDR behavior is mediated by additional residues within its sequence. Analysis of conservation pressure using a protein language model supported this aromatic residue specificity asymmetry. Phenylalanine residues in the F-rich IDR are under greater evolutionary constraint than tyrosine residues in the Y-rich IDR. We further showed that physicochemical features capturing aromatic identity recapitulated IDR colocalization, while proteome-wide analysis linked F-rich IDRs to ribosome biogenesis and transcription termination and Y-rich IDRs to RNA splicing and regulation. These findings reveal that specificity for condensate localization is encoded not simply by generalized aromatic residue content, but by aromatic residue identity, providing a molecular basis for selective interactions within condensates and for the functional diversification of IDRs across the proteome.

## Results

### Colocalization pattern of 14 puncta(+) IDRs reveals exceptions to pairwise feature similarity

To investigate colocalization behavior among condensate-forming IDRs, we selected 14 representatives from 41 condensate-forming [termed puncta(+)] IDRs identified in a previous study of 215 fusion oncoprotein-derived IDRs expressed in HEK293T cells^30^. In that study, unsupervised hierarchical clustering based on 25 sequence-derived physicochemical features associated with condensate formation classified the 41 IDRs into four groups with distinct feature enrichment profiles. To capture this feature diversity, we selected representatives from each cluster, including three IDRs from Group 1, six from Group 2, three from Group 3, and two from Group 4 (Supplementary Fig.1a)^30^.

To assess pairwise colocalization, each IDR was fused with mEGFP (G-) or mCherry (C-) at the N-terminus, and all 105 pairwise combinations, including self-colocalization IDR controls, were co-expressed in HEK293T cells (Fig. 1a, Supplementary Fig. 1a). IDR colocalization was assessed by the appearance of overlapping green and red condensates producing yellow coloration, whereas colocalization negative IDR pairs appeared as spatially distinct green and red condensates. The results are summarized in Fig. 1a, in which filled yellow circles indicate colocalization positive IDR pairs and filled grey circles indicate colocalization negative pairs. IDR pairs for which colocalization could not be assessed because one or both IDRs did not form condensates upon co-expression are indicated by open red circles. Two self-IDR control pairs, G-IDR-048 and C-IDR-048, and G-IDR-153 and C-IDR-153, also failed to form condensates and are indicated with open cyan circles. Finally, IDR-005, which exclusively forms cytoplasmic condensates, could not be broadly assessed for colocalization because most other IDRs formed nuclear condensates; these results are indicated by open cyan circles.

**Fig 1.**
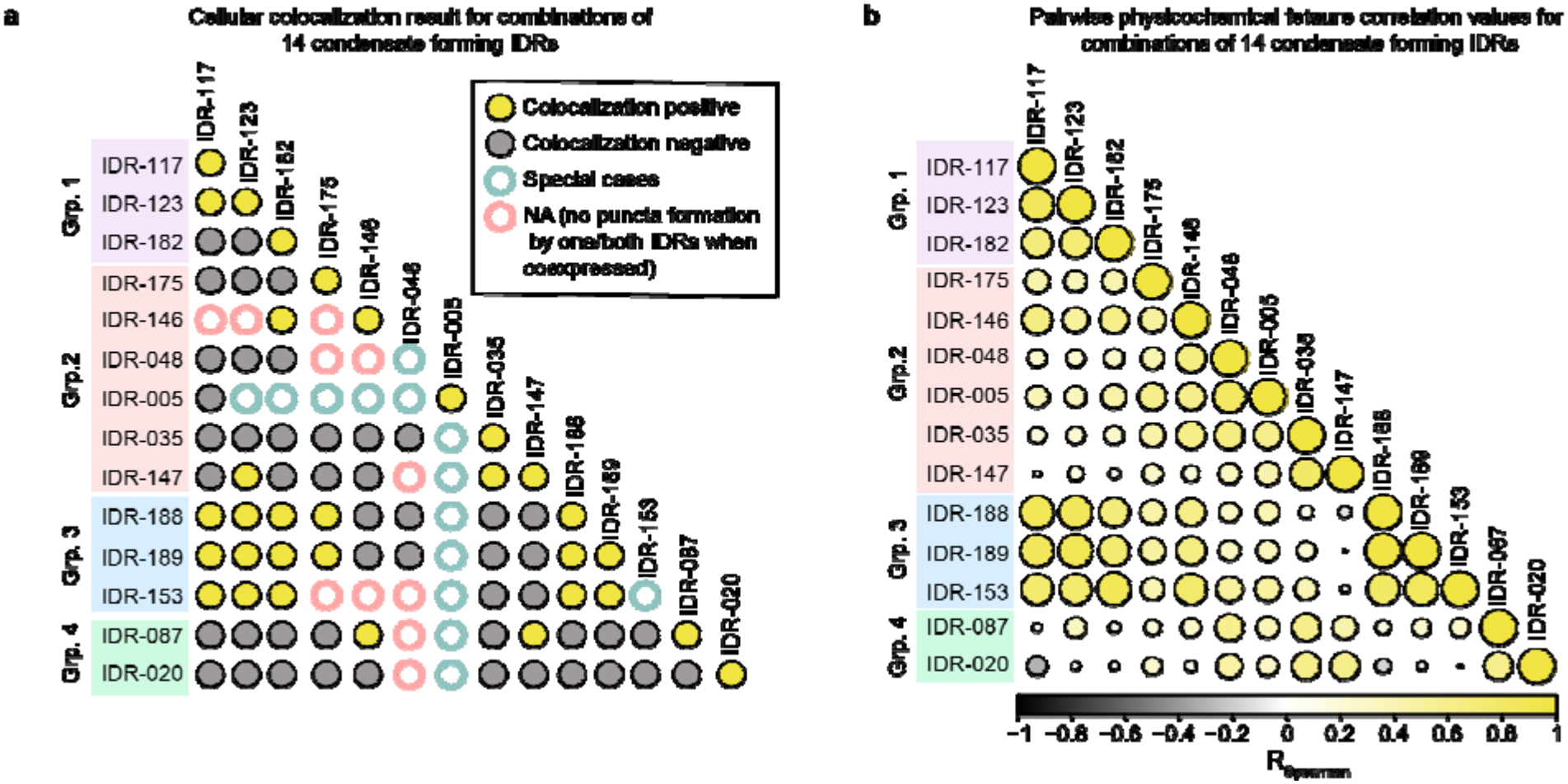
Landscape of pairwise IDR colocalization within condensates and corresponding physicochemical feature correlation values. (**a**) Results of 105 pairwise colocalization assays performed in HEK293T cells with 14 condensate-forming [puncta(+)] IDRs, including self-colocalization (see Fig. S1a). Filled yellow circles, colocalization positive; filled grey circles, colocalization negative; open blue circles, special cases (IDRs not localized in the same cellular compartment, see Methods); and open red circles, both IDRs did not form condensates upon co-expression. (**b**) Pairwise physicochemical feature correlation values for the 14 IDRs in (**a**). The color bar shows Spearman correlation coefficient (R_Spearman_) values for features of IDR pairs, where 1 (yellow) and –1 (black) represent perfect positive and negative R_Spearman_ values for IDR pairs, respectively, and 0 (white) represents a R_Spearman_ value of 0. The 14 IDRs were obtained from four distinct groups (Groups 1-4) based on 25 physicochemical features (see Fig. S1b)^30^.

IDR colocalization patterns partially reflected physicochemical feature group membership (Supplementary Fig.1b), with most IDRs in Groups 1 and 3 showing colocalization. These results suggest favorable heterotypic interactions between IDRs in these groups. In contrast, Group 2 and Group 4 IDRs predominantly formed non-overlapping condensates. Across all 91 non-self IDR pairs, colocalization was generally associated with high pairwise Spearman correlation coefficient values across the 25 physicochemical features (Fig. 1b), indicating that similarity in these sequence-derived properties is an important determinant of colocalization.

However, feature similarity alone did not fully explain colocalization behavior. Several Group 2 and Group 4 IDRs remained mutually immiscible despite exhibiting high pairwise feature correlations. For example, the two Group 4 IDRs, IDR-087 and IDR-020 did not co-localize with each other, and neither colocalized with the Group 2 IDR-035. Likewise, IDR-020 did not co-localize with the Group 2 IDR-147, despite high feature correlation for each of these pairs. A similar discrepancy was observed within three Group 1 IDRs. Although IDR-117, IDR-123, and IDR-182 belong to the same cluster and share highly similar physicochemical features, only IDR-117 and IDR-123 colocalized, whereas IDR-182 remained immiscible with both. In contrast, all three Group 3 IDRs (IDR-188, IDR-189, and IDR-153) co-localized with each of the three Group 1 IDRs, demonstrating broader pan-group miscibility.

We next examined amino acid enrichments across the 14 puncta(+) IDRs (Supplementary Fig. 2). Hierarchical clustering and principal component analyses (PCA) of amino acid enrichment profiles consistently identified overrepresentation of aromatic residues as the most distinguishing property of these sequences. In particular, phenylalanine (F) and tyrosine (Y) emerged as the most distinctive amino acids in the hierarchical clustering dendrogram (Supplementary Fig. 2a) and were the largest contributors to the first two principal components (PC1 and PC2) (Supplementary Fig. 2b). Along these principal components, IDR-117 and IDR-182 occupied near opposite extremes, whereas IDR-188, IDR-189, and IDR-053 were positioned intermediately (Supplementary Fig. 2c and d).

These observations suggest that differential incorporation of F and Y residues confers distinct interaction preferences on IDR-117 and IDR-182, whereas the mixed aromatic composition of IDR-188, IDR-189, and IDR-053 may enable interactions with both of the “pure” aromatic residue-enriched IDRs, consistent with their broader miscibility. These findings led us to hypothesize that the identity of enriched aromatic residues, rather than overall aromatic content alone, is a key determinant of IDR miscibility within condensates.

### Differential phenylalanine and tyrosine content distinguishes immiscible IDRs

To investigate the molecular basis underlying the effects of F and Y enrichment on IDR miscibility, we focused on three representative IDRs: the Group 1 IDRs, IDR-117 and IDR-182, and the Group 3 IDR, IDR-189 (Fig. 2a). Their contrasting miscibility relationships provide a tractable system for identifying the sequence properties that encode IDR coexistence within condensates (Fig. 2b and Supplementary Fig. 1b). All three IDRs were enriched (z-score > 1.5) in multiple physicochemical features associated with biophysical interactions, structural properties, aromatic residue content, and prion propensity (Fig. 2c). Although these enrichments were generally weaker for the Group 3 IDR-189 than for the two Group 1 IDRs (Fig. 2c), the overall physicochemical feature profiles for these three IDRs were highly similar. In contrast, their amino acid enrichments differed markedly relative to the human IDRome, with aromatic residue content emerging as the principal distinction. Specifically, IDR-117 (F-rich IDR) was enriched for phenylalanine (F) and depleted for tyrosine (Y), IDR-182 (Y-rich IDR) exhibited the opposite pattern, and IDR-189 (FY-rich IDR) contained a more balanced mixture of the two aromatic residues (Fig. 2d). These observations are in accord with the PCA of the IDRs using amino acid enrichment (Supplementary Fig. 2b–d).

**Fig 2.**
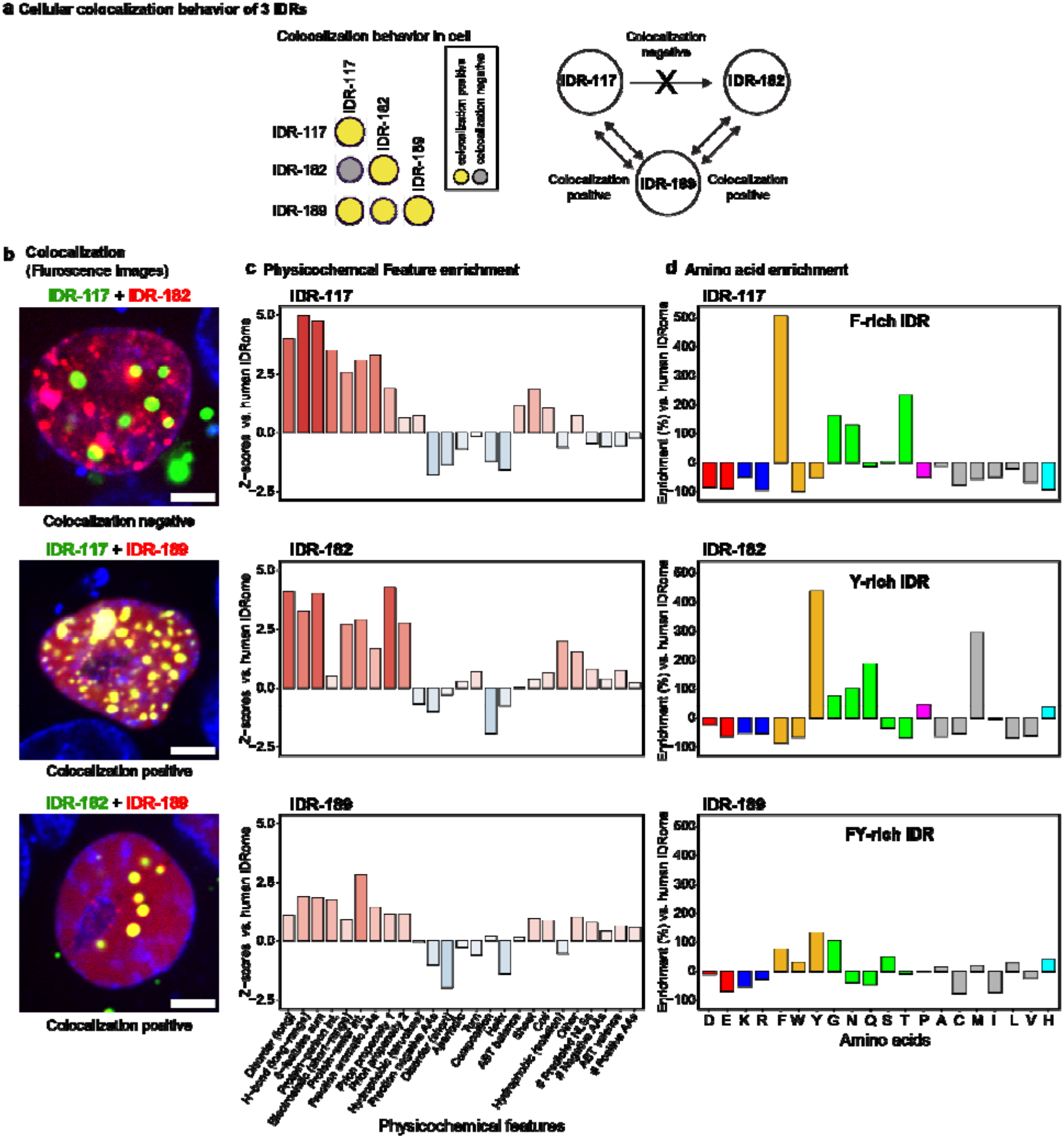
Pairwise condensate colocalization behavior of select F-rich, Y-rich, and FY-rich IDRs. (**a**) Schematic of pairwise, cellular condensate colocalization behavior of IDR-117 (F-rich), IDR-182 (Y-rich), and IDR-189 (FY-rich), as shown in Fig. 1a. (**b**) Representative fluorescence microscopy images of condensate colocalization of IDR-117 with IDR-182, IDR-117 with IDR-189, and IDR-117 with IDR-182. IDR names are colored according to their fluorescent tags, with green indicating mEGFP-tagged and red indicating mCherry-tagged constructs. In all images, the IDR signal is overlaid with the DNA signal (Hoechst dye, blue). All scale bars are 5 μm. (**c**) Bar plots of enrichment (or depletion) of 25 physicochemical features for IDR-117, IDR-182, and IDR-189 represented as z-scores. (**d**) Bar plots of enrichment or depletion of the 20 amino acids for IDR-117, IDR-182, and IDR-189. Physicochemical features and amino acid enrichment values were computed using the human IDRome as the reference (see Methods).

The three IDRs also formed condensates with distinct morphologies. F-rich IDR-117 formed few, large, spherical condensates in both the nucleus and cytoplasm, whereas Y-rich IDR-182 formed numerous small, irregular nuclear puncta. FY-rich IDR-189 produced abundant spherical nuclear puncta distinct from the other two IDRs noted above. These morphologies were independent of fluorescent tag identity, as confirmed by tag swapping and reciprocal labeling (Supplementary Fig. 3a–c). Therefore, to determine whether differential aromatic composition contributes directly to the immiscibility of F-rich IDR-117 and Y-rich IDR-182, we performed reciprocal F/Y substitutions in the F-rich and Y-rich IDRs to assess their effects on condensate properties and heterotypic compatibility. Phenylalanine residues in the F-rich IDR were progressively replaced with tyrosine, and tyrosine residues in the Y-rich IDR were replaced with phenylalanine. Quantitative image analysis using the PunctaTools platform^31^ revealed that the condensation and colocalization behavior of the two IDRs responded differently to aromatic residue substitutions (Supplementary Fig. 4, Supplementary Table 1). F to Y substitution in the F-rich IDR produced progressive, monotonic changes across condensate properties (Supplementary Fig. 4a, b). Partition coefficient (Kp) values decreased more than ten-fold (e.g., median Kp values dropped from 29.2 to 2.6), accompanied by reduced droplet volume (6-fold) and an increased puncta number (7-fold), indicating a transition from large, sparse to smaller, more numerous condensates (Supplementary Table 1). Despite the reported greater ability of tyrosine residues to promote phase separation compared to phenylalanine residues^27^, Y residues failed to morphologically substitute for F residues in the F-rich IDR, suggesting that phenylalanine makes sequence-specific contributions to condensate properties. In contrast, Y residue to F residue substitution in the Y-rich IDR produced only modest, non-monotonic changes in Kp values, and condensate number and size (Supplementary Fig. 4c, d, Supplementary Table 1), indicating that condensate properties are comparatively invariant to aromatic residue substitution in this sequence context.

We also examined nuclear partitioning using Pearson correlation between GFP intensity and Hoechst signal, a DNA-binding dye that marks DNA-dense chromatin regions and serves as a proxy for chromatin-rich nuclear compartments. For the F-rich IDR, the correlation between GFP and Hoechst signal was negative with the wild-type sequence and progressively increased toward zero upon mutation of F to Y residues (from –0.18 to –0.06), indicating a modest but gradual reduction in chromatin exclusion (Supplementary Fig. 4b, rightmost plot). In contrast, the Y-rich IDR exhibited a positive correlation with the wild-type sequence (0.45), which decreased significantly upon Y to F residue substitution (to 0.28 at 100% substitution), indicating reduced association with Hoechst-rich chromatin regions (Supplementary Fig. 4d, rightmost plot).

To investigate the basis of the asymmetric mutational responses, we analyzed per-residue evolutionary constraint using the protein language model ESM2^32^, which predicts mutational constraint (ESM2 score) from log-likelihood ratio (LLR) scores and identifies conserved residues important for function, including phase separation^33^. The F-rich IDR exhibited broadly negative LLR values and many near-zero ESM2 score values, indicating strong mutational constraint (Supplementary Fig. 5a, c), whereas the Y-rich IDR showed higher LLR and ESM2 score values across most positions, except for a constrained N-terminal region (Supplementary Fig. 5b, d). This difference was most evident at aromatic residues: phenylalanine residues in the F-rich IDR were highly constrained (mean ESM2 score = 0.40 ± 0.6) and frequently occurred within conserved FG motifs (Supplementary Fig. 5c)^34,35^, whereas tyrosine residues in the Y-rich IDR were substantially less constrained (mean ESM2 score = 1.7 ± 0.6; Supplementary Fig. 5d). These evolutionary constraint patterns parallel the effects of mutations on the condensate properties of the F-rich and Y-rich IDRs, respectively. Mutation of F to Y in the former IDR dramatically altered condensate properties (Supplementary Fig. 4a, b), consistent with functional importance implied by the low ESM2 score values of F residues in this IDR, while the benign effects of Y to F residue mutations in the latter IDR (Supplementary Fig. 4c, d) are consistent with the apparent reduced evolutionary importance of Y residues in the sequence context of the Y-rich IDR (e.g., additional residues in the sequence are evolutionarily important).

These analyses support the existence of two contrasting sequence architectures: a highly F-dependent interaction network formed by the F-rich IDR that is sensitive to aromatic identity, and a more distributed interaction landscape formed by the Y-rich IDR that engages additional amino acid types and is comparatively resilient to Y to F residue substitutions. We next asked whether these distinct architectures also determine heterotypic IDR interactions within condensates.

### Systematic F and Y substitutions determine heterotypic miscibility of IDRs within condensates in a sequence context-dependent manner

To test whether F or Y substitutions alter colocalization preferences for the aromatic residue-rich IDRs, we systematically assessed the miscibility of the respective mutant IDR constructs (e.g., with F mutated to Y, and vice versa) with the wild-type F-rich and Y-rich IDRs (Fig. 3a, Supplementary Fig. 6a, Supplementary Table 2). Co-expression assays showed that progressive F to Y substitutions in the F-rich IDR reduced colocalization with the wild-type F-rich IDR, as quantified by the Pearson correlation coefficient (PCC) between GFP and mCherry signals (median PCC, 0.85 to 0.43). Conversely, colocalization with the Y-rich IDR progressively increased (median PCC, 0.01 to 0.34), with the shift becoming pronounced at the 75% and 100% substitution levels (Fig. 3b, Supplementary Fig. 6b). These results suggest that phenylalanine residues in the F-rich IDR are the main drivers of this IDR’s interaction specificity. Replacing phenylalanine residues with tyrosines reduces F-mediated homotypic interactions (of the originally F-rich IDR) and enhances heterotypic interactions with the original Y-rich IDR. In contrast, reciprocal Y to F substitutions in the Y-rich IDR produced a non-monotonic response. Initial substitutions moderately increased colocalization with the F-rich IDR (median PCC, 0.10 at 50% to 0.21 at 75% Y to F), but further substitutions reversed this trend (median PCC, 0.21 at 75% and 0.11 at 100% Y to F), leading to reduced colocalization (Fig. 3c). Y to F variants of the Y-rich IDR also retained colocalization with the wild-type Y-rich IDR, with a median PCC of approximately 0.9 across all variants (Supplementary Fig. 6c). Thus, unlike the near-linear response of the F-rich IDR, Y to F aromatic substitution in the Y-rich IDR did not progressively reprogram IDR miscibility within condensates. This further supports the idea that tyrosine residues partner with additional sticker residues in the Y-rich IDR, likely glycine, asparagine, and glutamine residues (Fig. 2d), to mediate the specificity of IDR miscibility (within condensates) observed for this IDR and its Y to F variants.

**Fig 3.**
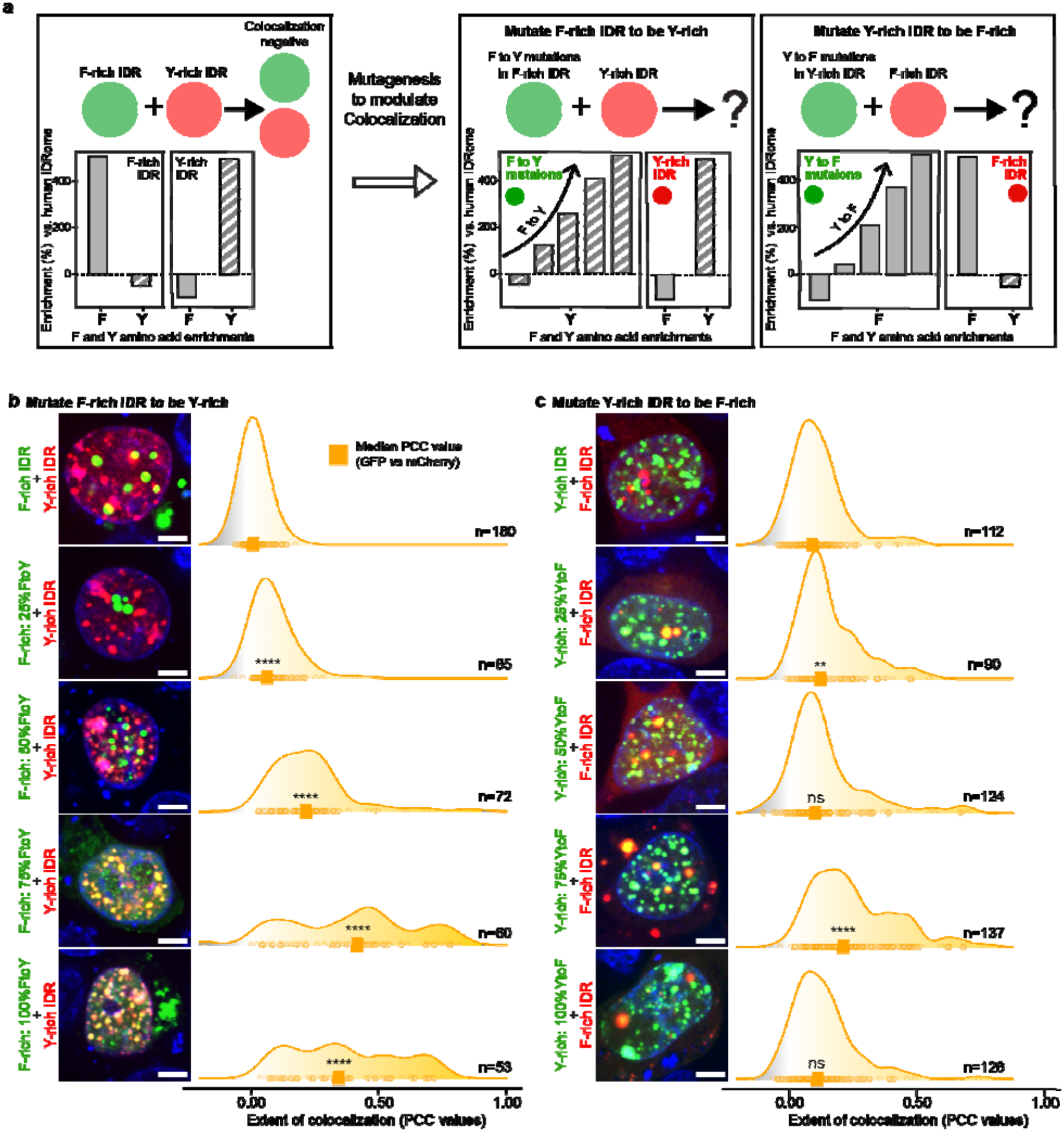
Pairwise condensate colocalization behavior of F-rich and Y-rich IDRs with their aromatic residue variants. (**a**) Experimental strategy for assessing the effects of progressive aromatic residue substitutions on IDR colocalization within condensates. The F-rich IDR (IDR-117) was progressively converted to Y-rich variants by stepwise F to Y substitutions (25, 50, 75, and 100%) and co-expressed with the Y-rich IDR (IDR-182). Conversely, the Y-rich IDR (IDR-182) was progressively converted to F-rich variants by stepwise Y to F substitutions (25, 50, 75, and 100%) and co-expressed with the F-rich IDR (IDR-117). (**b**) Representative fluorescence images and ridgeline density plots of Pearson correlation coefficient (PCC) values calculated from mEGFP and mCherry fluorescence intensities in individual cells to quantify colocalization within condensates formed by F-rich IDR variants with increasing F to Y substitutions (GFP-tagged) and the Y-rich IDR (mCherry-tagged). (**c**) Representative fluorescence images and ridgeline density plots of colocalization PCC values for individual cells for Y-rich IDR variants with increasing Y to F substitutions (GFP-tagged) and the F-rich IDR (mCherry-tagged). For fluorescence images in (**b**) and (**c**), merged mEGFP and mCherry images are shown as overlays, with the Hoechst/DNA channel shown in blue. IDR names are colored according to their fluorescent tags (green, mEGFP; red, mCherry). All scale bars are 5 μm. Orange boxes indicate median PCC values for all cells for a given IDR pair, and circles indicate PCC values for individual cells. n represents the number of cells analyzed. Statistical significance is indicated as follows: n.s., not significant; ** < 0.01; **** < 0.0001.

To define a subset of features specifically sensitive to F and Y residue identity and capable of capturing the physicochemical changes associated with mutagenesis-altered IDR miscibility, we performed a systematic in silico mutational screen of F-rich and Y-rich IDRs identified within the human IDRome (Fig. 4a). Reciprocal F for Y, and Y for F, substitutions were introduced across diverse F-rich and Y-rich IDR sequences (e.g., 63 F-rich and 60 Y-rich IDRs), generating mutational sets for each of the two IDR types (Fig. 4b). We identified a subset of 16 physicochemical features that were selectively sensitive to F/Y substitutions, thereby distinguishing aromatic residue type-specific from generalized IDR sequence features (Supplementary Fig. 7). These features captured multiple aspects of sequence behavior, including long-range and short-range disorder propensity, local flexibility, and structural bias toward coil, helix, sheet, or turn formation. They also included measures of interaction potential, such as π–π stacking propensity, as well as classical physicochemical properties like hydrophobicity, hydropathy, and amphiphilicity, which reflect how residues influence local solvation, compaction, and intermolecular contacts.

**Fig. 4.**
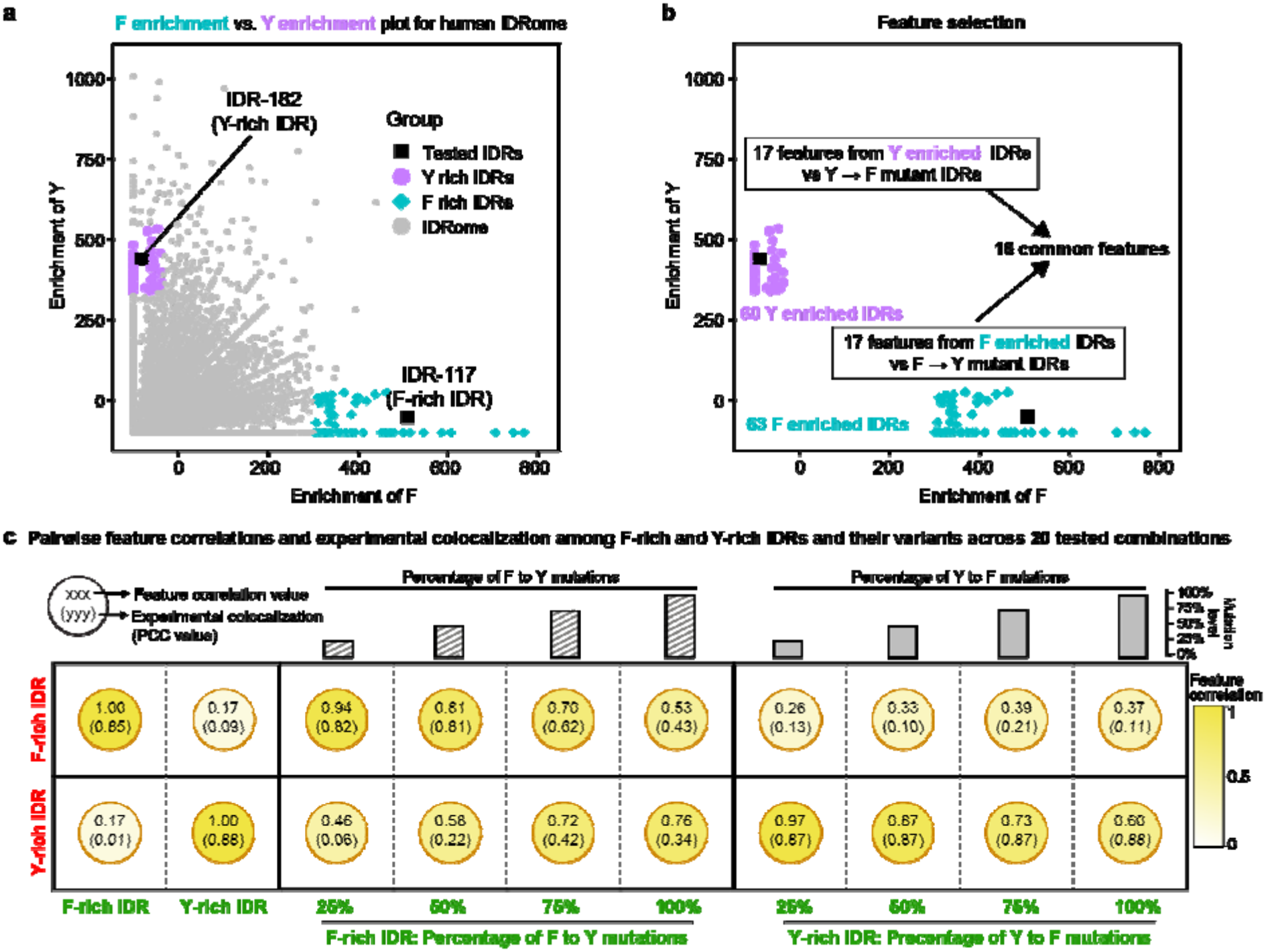
Identification of physicochemical features that distinguish between F– and Y-rich IDRs and their application to experimentally characterized IDRs and their variants. (**a**) Analysis of F (cyan) and Y (purple) enrichment in IDRs from the human proteome (human IDRome in grey), including IDR-117 (F-rich) and IDR-182 (Y-rich), respectively. Similar numbers of F– and Y-rich IDRs with enrichments similar to IDR-117 and IDR-182, respectively, were selected for physicochemical feature identification. (**b**) Identification of 16 physicochemical features that discriminate between 63 F-enriched IDRs (cyan) and 60 Y-enriched IDRs (purple) and their variants with F to Y and Y to F substitutions, respectively (see Methods for details). (**c**) Pairwise Spearman correlation coefficient values using the 16 F/Y-sensitive physicochemical features for F-rich and Y-rich IDRs and their variants, shown as numerical values within circles shaded in yellow according to the same values using the color scale on the right. The F to Y and Y to F substitutions are indicated numerically at the bottom of the matrix and by vertical bars at the top. Values in the circles in parentheses indicate the median PCC values obtained from image quantification of IDR colocalization from Figure 3b and c, and Supplementary Figure 6b and c. IDR labels for the rows and columns are color-coded according to the fluorescent tag (green; mEGFP-tagged and red; mCherry-tagged).

We next applied the 16 aromatic residue-discriminating physicochemical features in the analysis of the experimental colocalization behavior of the F-rich and Y-rich IDRs and their aromatic residue swap mutants. Spearman correlations between feature profiles for wild-type and mutant IDRs recapitulated experimental trends (Fig. 4c). For the F-rich IDR with the F to Y mutant series, feature correlation with wild-type F-rich IDR decreased from 0.94 to 0.53, consistent with the reduced feature compatibility and colocalization (median PCC 0.82 to 0.43; Supplementary Fig. 6b), while feature correlation with the Y-rich IDR increased from 0.17 to 0.76, paralleling enhanced colocalization (median PCC 0.06 to 0.34; Fig. 3b). For the F-rich IDR and Y to F mutant series, feature correlations showed a non-monotonic pattern, peaking at intermediate substitution (0.33 at 50% and 0.39 at 75% Y to F) before declining, mirroring experimentally observed colocalization behavior (median PCC, 0.10 at 50%, 0.21 at 75%, and 0.11 at 100% substitution; Fig. 3c). Although correlation with wild-type Y-rich IDR decreased from 0.97 to 0.60, colocalization remained largely unchanged (median PCC 0.87 to 0.88; Supplementary Fig. 6c). Thus, the 16 aromatic residue type-sensitive features successfully capture physicochemical determinants of IDR colocalization for the wild-type and F/Y swapped F-rich and Y-rich IDRs, linking aromatic residue identity to emergent pairwise miscibility within condensates.

These results establish that phenylalanine and tyrosine are not interchangeable stickers involved in condensate formation. Their effects on phase transitions and heterotypic interactions underlying IDR miscibility with condensates depend not only on their intrinsic amino acid chemistry but also on the sequence context in which they occur. Features specifically sensitive to F and Y residue identity are able to quantitatively explain the variable miscibility behavior associated with modulating the F and Y residue composition of the experimentally tested F-rich and Y-rich IDRs.

### Biological implications of selective condensate partitioning of F-rich and Y-rich IDRs

We next asked whether other condensate-forming F-rich and Y-rich IDRs within human proteins have aromatic residue-specific physicochemical feature profiles similar to those, respectively, of the tested F-rich and Y-rich IDRs. To address this question, we analyzed the entire human IDRome and identified 182 F-rich and 194 Y-rich IDRs that were additionally predicted to form condensates [termed puncta(+)]. These IDRs, respectively, mapped to 153 proteins with F-rich IDRs and 161 proteins with Y-rich IDRs. Because the tested F-rich and Y-rich IDRs were immiscible within condensates, we next asked whether preferential colocalization of proteins with F-rich or Y-rich IDRs, respectively, provides a basis for selective organization of biological functions.

The values of physicochemical feature correlations across the set of F-rich IDRs were generally lower than these values across the Y-rich IDR set (0.14 ± 0.44 versus 0.33 ± 0.40, respectively), indicating greater physicochemical diversity across the F-rich set (Supplementary Fig. 8a). To assess how feature similarity relates to function, we performed correlation threshold-based gene ontology (GO) enrichment analysis using an odds ratio-based statistical approach (see Materials and Methods). For proteins with F-rich IDRs, GO enrichment odds ratios remained close to baseline across low to intermediate correlation value thresholds but exhibited a pronounced, sharp transition at high feature similarity (correlation value threshold ≈ 0.8-1), where odds ratios increased dramatically (>10–30-fold), particularly for Biological Process (BP) terms, indicating the emergence of functionally coherent protein subsets (Supplementary Fig. 8b, top panel). Cellular Component (CC) and Molecular Function (MF) terms exhibited similar but weaker trends. In contrast, proteins with Y-rich IDRs showed only modest changes in enrichment odds ratios across the full range of correlation threshold values for the three types of GO terms and did not display sharp linear increases at high feature similarity (Supplementary Fig. 8b, bottom panel). This weaker relationship suggested that, within proteins with Y-rich IDRs, physicochemical similarity is less tightly coupled with discrete functional specialization in comparison with proteins with F-rich IDRs.

We next used a dimensionality reduction approach to identify protein groups underlying these feature correlation-dependent enrichment patterns. Specifically, we constructed Uniform Manifold Approximation and Projection (UMAP) embeddings for F-rich and Y-rich IDRs using distance matrices defined as (1 − ρ), where ρ is the Spearman correlation value across the 16 F and Y residue-sensitive physicochemical features. We then identified clusters in the UMAP embedding (see Methods for details) and performed GO enrichment and subcellular localization analyses for each cluster by mapping the IDRs to their parent proteins (Fig. 5). For F-rich IDRs, three clusters were observed, with Clusters 1 and 3 comprised of proteins with enriched GO functional terms (Fig. 5a). The 43 proteins in Cluster 1 displayed moderate feature correlation values (ρ = 0.61 ± 0.20) and were enriched for Biological Process terms including ribosome biogenesis, rRNA processing, and regulation of transcription termination. The 63 proteins in Cluster 3 also displayed moderate feature correlation values (ρ = 0.56 ± 0.24) and were enriched primarily for the Biological Process term, negative regulation of transcription termination. The 33 proteins in Cluster 2 did not show significant GO functional term enrichments. Localization analysis further distinguished these clusters (Supplementary Table 3). Cluster 1 was enriched for nucleolar proteins, including DDX10, NOL10, RRS1, NOP56, TTF1, PPAN, and SRFBP1, with additional nucleoplasm proteins, including ISG20L2 and SCAF8, and the cytosolic protein TTF2. Cluster 3 was enriched in nucleoplasm proteins, including SCAF4 and SCAF8. In contrast, Y-rich clusters showed broader and more overlapping functional enrichment (Fig. 5b). Significantly enriched GO Biological Process terms were detected in all but one cluster and were also enriched among the noise points. Many of these terms were related to RNA splicing and its regulation, including in Clusters 3′ and 4′ with strong (ρ = 0.84 ± 0.13) and moderate (ρ = 0.56 ± 0.22) feature correlation, respectively, and among the noise points, despite much weaker feature correlations (ρ = 0.33 ± 0.37). Cluster 1′ was enriched in cilium movement, ribosome biogenesis, and rRNA processing terms with moderately strong feature correlation (ρ = 0.66 ± 0.21).

**Fig 5.**
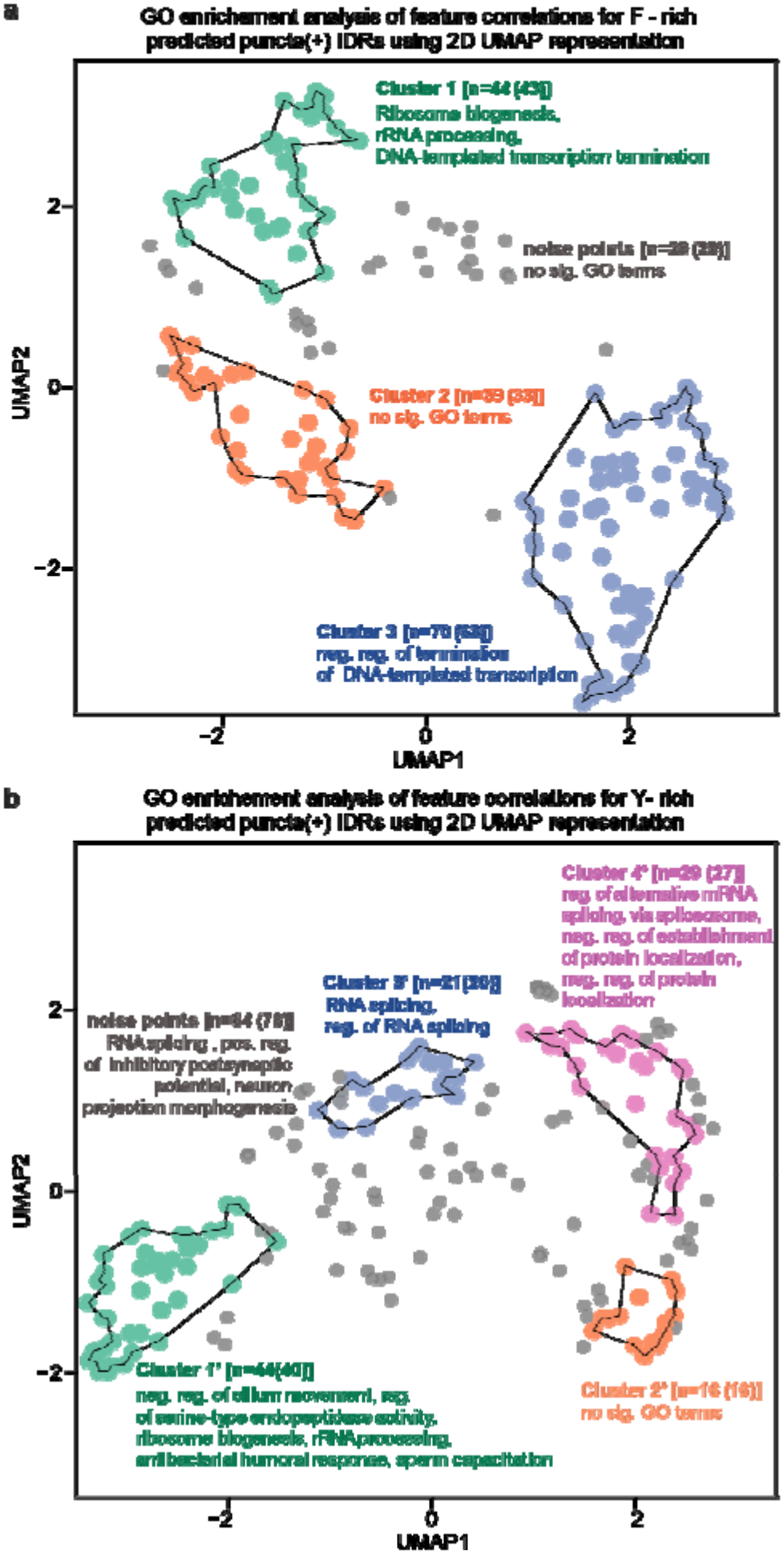
Human F– and Y-rich IDRs predicted to form condensates are associated with distinct biological functions. (**a**) Two-dimensional (2D) embedding of the pairwise physicochemical feature correlation values (converted to distances; see Methods for details) for 182 F-rich (**a**) and 194 Y-rich (**b**) predicted condensate-forming human IDRs. In (**a**) and (**b**), the colored clusters are labeled with the number of IDRs (proteins) per cluster and enriched Gene Ontology (GO) biological process terms from semantic similarity analysis. The 2D embeddings based on pairwise IDR feature correlations were obtained using UMAP, with clusters identified by HDBSCAN; each point represents an IDR, colored by cluster membership (see Methods).

Localization analysis was consistent with the enrichment of Y-rich clusters in RNA-processing functions (Supplementary Table 3). Cluster 1′ showed more heterogeneous localization, including nucleolar proteins, NGDN, RPL29, UTP3, and NOP58, as well as proteins annotated to the nucleoplasm, cytosol, centrosome, endoplasmic reticulum, focal adhesions, and plasma membrane. Cluster 3′ was dominated by nucleoplasm proteins involved in pre-mRNA splicing and RNA metabolism, including CCNL1, CCNL2, CLK2, PQBP1, PRPF38A, RBM15, SRSF5, SRSF7, SRSF8, TRA2B, and ZRANB2. It also included nuclear speckle-associated proteins, such as CWC22 and SRSF6. Cluster 4′ similarly contained nucleoplasm RNA-binding proteins, including KHDRBS1, KHDRBS3, RBM15, RBMX, and TRA2B, as well as the nucleolar-localized protein TRA2A. The noise points were enriched in nucleoplasm and nuclear speckle-associated proteins but also included proteins from diverse cellular compartments.

These analyses reveal distinct proteome-wide organizational patterns for proteins containing F-rich and Y-rich IDRs predicted to form condensates. F-rich IDRs, as a class, showed greater overall feature diversity, but highly similar sequences formed discrete functional groups, particularly within nucleolar and ribosome-biogenesis-associated protein networks. In contrast, Y-rich IDRs showed greater feature similarity and overlapping functional enrichment across multiple clusters with varying feature correlations, with prominent associations with nucleoplasmic, nuclear speckle-associated, and RNA-splicing protein networks. These results imply that feature similarity is more strongly coupled to functional specificity in proteins with F-rich IDRs, whereas those with Y-rich IDRs occupy a broader functional landscape in which related biological processes are distributed across more heterogeneous sequence groups.

## Discussion

Miscibility within condensates provides a mechanism for biomolecules to share a cellular microenvironment and collectively contribute to biological function^1,36^. This mechanism of biomolecular organization impacts numerous biological processes, including transcription, RNA processing, chromatin regulation, and signaling, by mediating co-partitioning of select proteins, nucleic acids, and cofactors^14,16,37^. IDRs are critical participants in this functional colocalization mechanism because their sequences often encode formation of multivalent interaction networks that underlie phase transitions and because the specificity of the formed networks can be tuned by residue composition, sequence patterning, post-translational modifications, and interactions with other biomolecules, including RNA and chromatin^24,28,30,38,39^. This has led to increasing focus on IDR-mediated condensate specificity and its molecular determinants.

In this study, we show that aromatic residue identity is associated with differences in condensate compatibility, extending beyond its established role in promoting phase separation. Although phenylalanine and tyrosine are often considered similar aromatic stickers, our results indicate that they can have distinct effects depending on sequence context, as exemplified by the two divergent aromatic-rich F-rich and Y-rich IDRs examined here. The F-rich IDR is derived from the NUP98::HOXD13 fusion oncoprotein; the IDR retains the NUP98-derived FG segment, which promotes robust homotypic association^34,35^. The sensitivity of this sequence to F to Y substitution, along with the strong predicted evolutionary constraint of almost all F residues from the ESM2 mutational tolerance score, suggests that individual FG elements make non-redundant contributions to condensate identity. Concomitantly, these variants with F to Y substitutions lose miscibility with the wild-type F-rich IDR while gaining miscibility with the Y-rich IDR, indicating that increased tyrosine content modulates not only material properties but also interaction specificity. In contrast, the Y-rich IDR is derived from the SS18::SSX1 fusion oncoprotein and follows a different organizational logic. Its relative tolerance to Y to F substitution suggests a more redundant and distributed interaction network, in which tyrosine residues act in concert with polar residues and low-complexity patterning to support multiple overlapping interactions. Unlike the F-rich NUP98-derived IDR, the SS18::SSX1 fusion oncoprotein is known to associate with chromatin through its N-terminal SS18 SNH domain and the low-complexity QPGY region^40^. Consistent with its functional importance, the SNH domain also exhibited low ESM2 mutational tolerance scores, indicating strong evolutionary constraints. Together, these findings suggest that the effects of aromatic residues on condensate compatibility depend strongly on sequence context and highlight aromatic residue identity as a sequence feature variably associated with condensate miscibility.

Our proteome-wide analysis suggests that proteins with F-rich and Y-rich IDRs participate in different types of functional organization. F-rich IDRs showed stronger functional coherence only at high feature similarity, whereas Y-rich IDRs displayed broader and more overlapping functional associations. Subcellular localization analysis revealed distinct compartmental preferences for F-rich and Y-rich protein clusters. F-rich clusters were predominantly enriched for nucleolar proteins involved in ribosome biogenesis and nucleolar organization, including DDX10 and NOL10, which have been experimentally established to form co-condensates in NUP98::DDX10-driven leukemia^41^. In contrast, Y-rich clusters were primarily enriched for nucleoplasm and nuclear speckle-associated proteins, particularly RNA-binding proteins and splicing factors. The Y-rich protein set included several arginine/serine-rich SR-family splicing factors, which regulate pre-mRNA splicing and mRNA processing and are often associated with nuclear speckles^42,43^. Despite their differences, F-rich and Y-rich proteins also shared a common enrichment in nuclear RNA metabolism and RNA processing functional terms. SCAF8 protein, involved in nuclear RNA processing, was directly shared between the two groups, while related proteins such as NOP56/NOP58 and SCAF8/SCAF4 linked them through rRNA processing and nuclear RNA metabolism. Thus, these findings suggest that distinct aromatic interaction grammar contributes to different modes of cellular organization with distinct subcellular and functional associations.

In summary, our findings support a model in which broad physicochemical features define general condensate behavior, whereas aromatic identity and local sequence context specify selective compatibility within condensates. By integrating quantitative cellular measurements with sequence-derived features, targeted mutagenesis, evolutionary constraints, and proteome-wide functional analyses, we define a molecular framework for how IDRs encode selective condensate organization and functional diversification. This framework moves beyond classifying IDRs as condensate-forming or non-condensate-forming and instead provides a basis for deciphering which IDRs can mix within condensates, remain separate, or change interaction preference after mutation. These insights have important implications for understanding fusion oncoproteins, from which the IDRs under study were derived, and, more broadly, IDR-containing proteins in general and their disease-linked sequence variants. Importantly, our findings provide a rational basis for the design of synthetic condensates in the future.

We note several limitations of this work. First, our mechanistic analyses focused on a limited number of aromatic-rich IDRs, and it remains to be determined how broadly the principles we elucidated apply across diverse condensate-forming proteins. Second, copartitioning of IDRs within condensates was assessed primarily through imaging-based colocalization measurements, which provide an indirect readout of miscibility rather than a direct thermodynamic measure of mixing behavior. Third, although our data demonstrate that phenylalanine and tyrosine can have distinct effects on condensate organization, the molecular basis for these differences remains unresolved. In particular, the relative contributions of aromatic stacking, solvation, hydrogen bonding, and interactions with other cellular components were not directly examined. Finally, because our experiments were performed in cells, we cannot exclude contributions from chromatin, RNA, or other endogenous factors to the observed condensate behaviors. Future biochemical and biophysical studies will be important for defining the molecular mechanisms underlying aromatic residue-dependent differences in condensate compatibility. Nevertheless, the ability of aromatic substitutions to alter condensate miscibility highlights aromatic residue identity as a useful tool for dissecting the chemical basis of selective condensate organization.

## Methods

### IDR selection for in-cell colocalization assay

Fourteen fusion oncoprotein-derived intrinsically disordered regions (FO-IDRs) were selected for dual-color colocalization studies from a set of 41 puncta(+) FO-IDRs identified in our previous work^30^. In that study, the 41 puncta(+) FO-IDRs were clustered into four groups based on 25 sequence-derived physicochemical features, with each group exhibiting distinct compositional enrichment patterns. To capture the diversity represented across these clusters, we selected FO-IDRs from each group: three from group 1, six from group 2, three from group 3, and two from group 4.

### Cloning

We previously reported a library of 41 puncta(+) FO-derived IDRs^30^. Wild-type IDR constructs were amplified by PCR using the corresponding FO DNA as a template. Mutant constructs were synthesized as gBlocks Gene Fragments (Integrated DNA Technologies, IDT). PCR amplification was performed using Q5 High-Fidelity 2× Master Mix (New England Biolabs), with primers designed to incorporate 5′ NotI and 3′ XbaI restriction sites.

PCR products and the CL20 destination vector containing either an N-terminal mEGFP or mCherry tag were digested with NotI and XbaI restriction enzymes and ligated using the Quick Ligation Kit (New England Biolabs) according to the manufacturer’s instructions. Ligation products were transformed into chemically competent NEB 5-alpha cells for plasmid propagation. All constructs were verified by whole-plasmid sequencing prior to use.

### Cell culture and transient transfections

HEK293T cells (ATCC; RRID) were cultured in high-glucose DMEM (Gibco) supplemented with 10% fetal bovine serum (FBS; HyClone), 1× penicillin–streptomycin (Gibco), and 6 mmol/L L-glutamine (Gibco), and maintained at 37°C in a humidified atmosphere containing 5% CO₂. Cells were routinely tested for Mycoplasma contamination every two months using PCR-based detection (e-Myco Plus, LiLIF) and were authenticated by short tandem repeat (STR) profiling using the PowerPlex Fusion system at the St. Jude Hartwell Center. Cells were used for a maximum of 25 passages following thawing.

All IDRs were expressed as N-terminal fusions to monomeric EGFP (mEGFP) or mCherry. For colocalization experiments, HEK293T cells were co-transfected in 96-well plates with two plasmids: one encoding an mEGFP-tagged IDR and the other encoding an mCherry-tagged IDR. Each plasmid was transfected at 100 ng per well using FuGENE HD transfection reagent (Promega) according to the manufacturer’s instructions. For single-transfection experiments, cells were transfected in 96-well plates with 100 ng of a single plasmid DNA construct. All IDR constructs were transfected under identical experimental conditions, including plasmid amount, transfection protocol, and incubation period.

### Confocal microscopy imaging

All microscopy images were acquired using a 3i Marianas imaging system (Denver, CO) equipped with a Yokogawa CSU-W spinning-disk confocal microscope, a 100× Zeiss objective, 405 nm (Hoechst), 488 nm (mEGFP), and 561 nm (mCherry) laser lines, and controlled using SlideBook software v6.0 (RRID; 3i). For dual-color colocalization experiments, three-dimensional images were acquired as z-stacks with 0.6 μm spacing between optical sections over a total imaging depth of 12 μm. For single-color imaging experiments, three-dimensional images were acquired as z-stacks with 0.3 μm spacing between optical sections over a total imaging depth of 12 μm. Live HEK293T cells were imaged 24 h post-transfection at 37°C in phenol red–free DMEM containing high glucose (Gibco), supplemented with 10% fetal bovine serum (FBS), 1× penicillin–streptomycin, 6 mmol/L L-glutamine, and 25 mmol/L HEPES.

### Quantitative image analysis

Fluorescence microscopy images of mEGFP– and mCherry-tagged IDRs were segmented and quantified using the PunctaTools pipeline^31^. Briefly, individual nuclei were identified using the Hoechst channel as the primary segmentation signal using the Cellpose algorithm^44^.

An ilastik-based machine-learning pixel classification workflow was trained on intensity-normalized GFP/mCherry images and used to segment puncta within individual nuclei. Ilastik (v1.4.0) is an interactive machine-learning framework for bioimage analysis that supports pixel classification and segmentation workflows^45^. Quantitative measurements were then extracted for all segmented cells. Cells were excluded from analysis if their volume was less than 250 μm³, indicative of mis-segmentation or cells that were partially out of frame. Cells were additionally excluded if their mean GFP and mCherry intensity were below the mean background fluorescence or above a predefined upper intensity threshold, indicative of insufficient or aberrantly high signal, respectively. Additionally, for colocalization analysis from dual-transfection experiments with both mEGFP and mCherry IDRs, outliers were identified separately for GFP and mCherry mean intensity using the 1.5× interquartile range (IQR) criterion. Only nuclei containing >2 GFP puncta and >2 mCherry puncta were included. Pearson’s correlation coefficient was calculated between GFP and mCherry fluorescence intensities across the entire nucleus, and the resulting distributions were visualized as ridgeline density plots using the *geom_density_ridges_gradient* function from *ggridges* package (v0.5.7). *P* values were computed relative to the wild-type using the *stat_compare_means* function using the default *wilcox.test* option from *ggpubr* package (v0.6.3) in R.

### Feature correlation and amino-acid enrichment analyses for the 14 puncta(+) IDRs

For analyses of the in-cell colocalization assay of the 14 selected puncta(+) IDRs, 25 sequence-derived physicochemical features from our previous work were used^30^. These were the most discriminatory physicochemical features to distinguish between puncta(+) and puncta(-) IDRs. The 25 physicochemical features of the 14 puncta(+) IDRs were converted to z-score using human IDRome as background before computing the pairwise Spearman correlations of the features. Spearman correlations were computed using *cor.mtest* function from *corrplot* package (v0.95) in R.

Amino acid enrichment for each IDR sequence was calculated using Eq. 1,

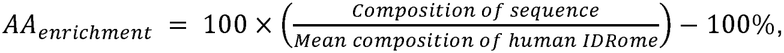

where *Composition of sequence* is the fraction of a given amino acid in the IDR sequence of interest, and *Mean composition of the human IDRome* is the mean fraction of the same amino acid across a reference database of human IDR sequences (human IDRome). Principal component analysis (PCA) of the 14 selected puncta(+) IDRs was performed in R using the *prcomp* function from the base *stats* package (v4.2.1) on *AA_enrichment_* values from Eq. 1. PCA results were visualized using the *fviz_pca_\** functions in the *factoextra* package (v.2.0.0).

### Residue-level mutational constraint profiling using ESM-2

Residue-level mutational log-likelihood ratio (LLR) scores for all possible single amino acid substitutions were computed using the pretrained ESM-2 protein language model (ESM2-t33-650M-UR50D) ^32^ provided by the fair-esm Python package (v2.0.0; Meta AI) and PyTorch (v2.7.0). For each protein sequence, each residue was masked individually while the remainder of the sequence was kept unchanged, and the model was used to predict the conditional probability distribution over the 20 standard amino acids at the masked position. LLR scores were calculated as the difference between the predicted log probability of a substituted amino acid and that of the wild-type residue at the same position:

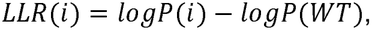

where positive LLR values indicate substitutions predicted to be more probable than the wild-type residue, whereas negative values indicate less probable substitutions. Masked positions were processed in batches to improve computational efficiency, and the resulting LLR matrices were exported for downstream analyses.

Residue-level ESM-2 entropy scores were calculated from the LLR values following Zhang et al. ^33^. For each residue position, LLR values for the 20 amino acids were transformed into a normalized probability distribution using a softmax transformation,

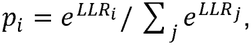

and residue-level mutational constraint (ESM-2 score) was quantified as the Shannon entropy,

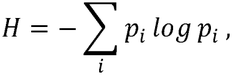

where lower entropy indicates stronger mutational constraint and higher entropy indicates weaker constraint.

### Identification of F/Y-sensitive physicochemical features

To identify physicochemical features underlying the distinct puncta colocalization behaviors of the F-rich IDR-117 and Y-rich IDR-182, and their F↔Y variants, we analyzed human IDRs spanning a range of F and Y enrichment values. We first mapped IDRs in the human IDRome onto a two-dimensional plot of F and Y enrichment to identify sequences with aromatic-residue composition similar to those of IDR-117 and IDR-182. Using IDR-117 and IDR-182 as references, we adjusted the F and Y enrichment cutoffs to identify F-rich and Y-rich IDR groups of approximately equal size. We defined F-rich IDRs as sequences with 300−800% F enrichment and <50% Y enrichment, yielding 63 IDRs, and Y-rich IDRs as sequences with <−35% F enrichment and 335−535% Y enrichment, yielding 60 IDRs. The resulting groups were of similar size (63 F-rich and 60 Y-rich IDRs), enabling balanced comparisons of physicochemical features between the two groups. These sequence sets were subsequently used to identify physicochemical features sensitive to F↔Y substitutions.

We then computed ∼600 physicochemical and sequence-derived features, including LLPS-relevant physicochemical features (38 features) from SAK^46^, amino-acid property scale-based features from AAindex v9.2 ^47^ (553 features) grouped into 12 classes, and weak biophysical interaction-based features from LLPhyScore^48^ (9 features). Next, using two-sided Wilcoxon rank-sum tests, we identified 17 physicochemical features that changed significantly (p-value ≤ 0.05) following F→Y substitutions in the 63 F-rich IDRs and, independently, 17 physicochemical features that changed significantly (p-value ≤ 0.05) following Y→F substitutions in the 60 Y-rich IDRs. Finally, we identified 16 common physicochemical features that were significant in both comparisons. Of these, two features were derived from SAK, four from LLPhyScore, and the remaining 10 from AAindex, representing 10 distinct AAindex classes.

### Associating F/Y-sensitive feature correlation with gene ontology (GO) enrichment

*Statistical approach.* To determine whether positively correlated proteins containing predicted puncta(+) F-rich (or Y-rich IDRs) were enriched for shared functional annotations, IDR-level correlation matrices based on the 16 F/Y-sensitive physicochemical features were aggregated to the protein level. Puncta propensity was predicted using the IDR-Puncta machine learning model described previously ^30^. For each pair of proteins, the protein-level Spearman correlation (ρ) was defined as the maximum correlation observed among all IDR pairs spanning the two proteins. Self-correlations were excluded from all analyses. Gene Ontology (GO) annotations for biological process (BP), cellular component, and molecular function were obtained from UniProtKB (version) and assigned to proteins. Redundant GO terms associated with the same protein were removed. A protein pair was considered to share functional annotation if the two proteins had at least one GO term in common. Protein pairs were classified as positively correlated at correlation thresholds ranging from 0.1 to 0.9. At each threshold, enrichment of shared GO annotations among highly correlated protein pairs was evaluated using a two-sided Fisher’s exact test on a 2 × 2 contingency table comparing highly correlated and lower-correlated protein pairs. Odds ratios and corresponding *P* values were calculated to quantify the association between correlation strength and shared functional annotation.

*Dimensionality reduction approach.* We used unsupervised learning to determine whether similarity in physicochemical features is associated with similarity in functional enrichment profiles. For each predicted puncta(+) F-rich (or Y-rich) IDR, the values of the 16 F/Y-sensitive physicochemical features were rank-transformed within-IDR before dimensionality reduction to capture Spearman correlation (ρ) between IDR pairs based on the 16-feature profiles. Thus, IDR pairs with similar relative feature profiles have higher ρ and correspondingly smaller distances.

Two-dimensional embeddings were generated using Uniform Manifold Approximation and Projection (UMAP) implemented in the *uwot* package (v0.2.4) in R, using correlation distance (metric = “correlation”), 30 nearest neighbors, a minimum distance of 0.01, spread of 1, spectral initialization, and 500 optimization epochs. The random seed was fixed at 42 to ensure reproducibility. Clusters were identified in the UMAP embedding using hierarchical density-based spatial clustering of applications with noise (HDBSCAN), implemented in the *dbscan* package (v1.2.4), with minPts = 15. Observations not assigned to a stable density cluster were classified as noise (cluster 0) and excluded from cluster boundary estimation. For visualization, cluster boundaries were computed using the *concaveman* package (v1.2.0). Concave hulls were generated independently for each non-noise cluster containing at least 10 observations using a concavity parameter of 2. These hulls were used solely for graphical visualization and were not incorporated into clustering or downstream statistical analyses.

For each cluster, GO BP enrichment analyses were performed on the proteins containing predicted puncta(+) F-rich (or Y-rich) IDRs using the *gprofiler2* package (v0.2.4) with proteins from human IDRome as the background. The *rrvgo* package (v1.10.0) was used to simplify the redundancy of GO BP terms by grouping similar terms based on their semantic similarity using the Wang method with similarity threshold values of 0.7. The Wang method is a graph-based method that uses the topology of the GO graph structure to compute semantic similarity^49^. Higher similarity thresholds result in fewer groups of GO terms. Subcellular locations of the proteins in the grouped GO BP terms for each cluster were obtained from The Human Protein Atlas by mapping the UniProt IDs. Only the “Subcellular main location” annotation was used. All analyses were performed in R (v4.2.1).

## Acknowledgments

We thank Dr. Pilong Li for helpful discussions regarding the manuscript and Dr. Steven W. Whitten for generously providing the AAindex classification.

## Author Contributions

S.M., S.T. and R.W.K. conceptualized the study and developed the methodology. S.M. performed the cell-based screening experiments, acquired imaging data, conducted formal analysis, and interpreted the results. S.T. developed and implemented the software and bioinformatic workflows, including protein language model analyses, and contributed to data interpretation. D.W.B. contributed to image analysis. S.M. and S.T. generated the figures and visualized the data. S.M., S.T. and R.W.K. wrote the original draft of the manuscript. S.M., S.T., D.W.B. and R.W.K. reviewed and edited the manuscript. R.W.K. supervised the study and acquired funding.

## Corresponding author

Correspondence and requests for materials should be addressed to S.M., S.T., or R.W.K.

## Supplementary Data

Supplementary Figures (S1-S8) and Supplementary Tables (S1-S3) are provided as additional files.

## Data and materials availability

All IDR plasmids used in this study have been deposited with Addgene (https://www.addgene.org/Richard_Kriwacki/). Source data are provided with this paper.

