## Supplementary Figures for "Aromatic residue identity encodes context-dependent miscibility within biomolecular condensates"

**This PDF file includes:**

Supplementary Figures

Figs. S1 to S8

**Other Supplementary Materials for this manuscript include the following:**

Supplementary Table S1 to S3

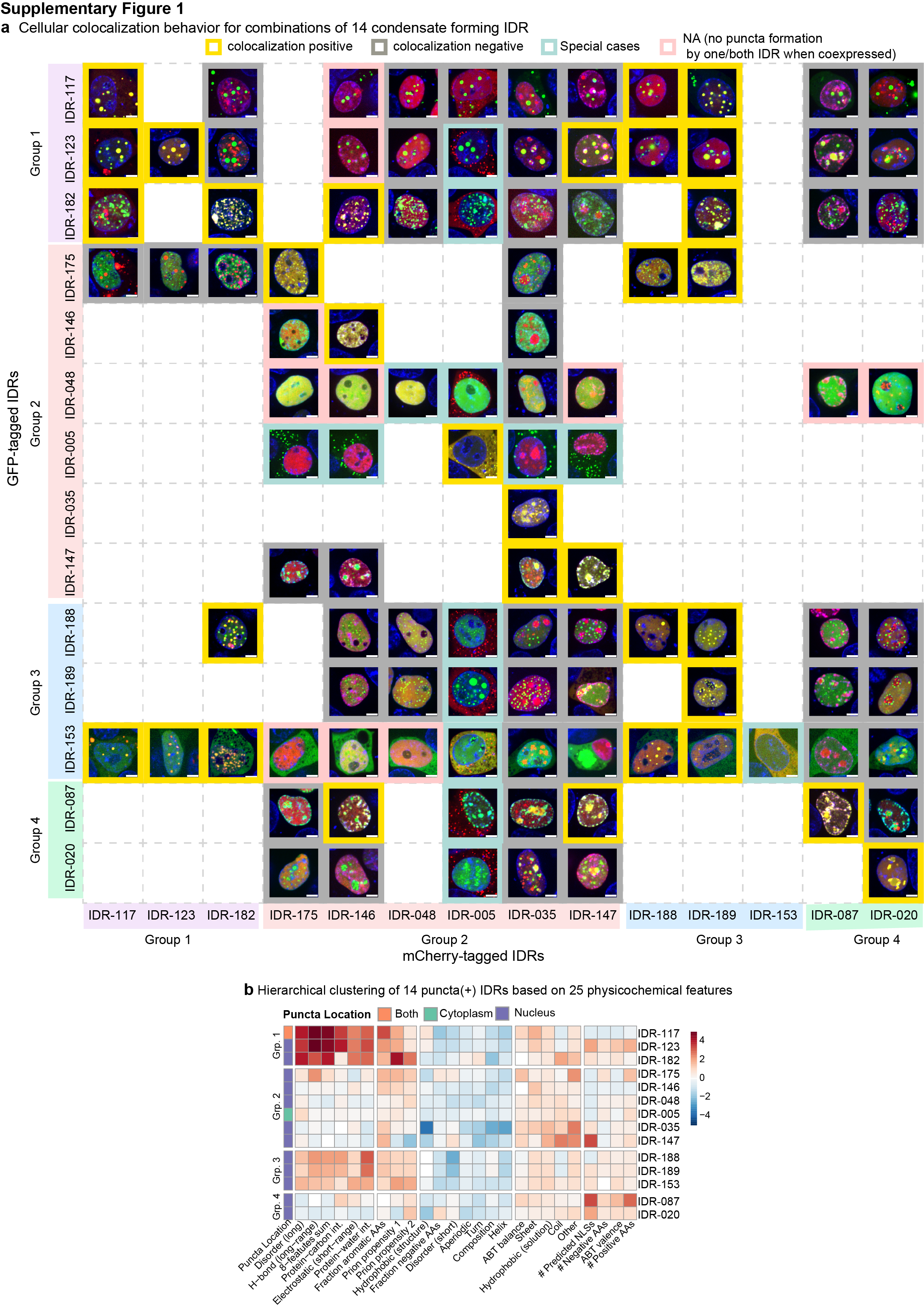

**Fig. S1. In-cell pairwise puncta colocalization behavior of condensate-forming IDRs and their physicochemical features.** (**a**) Representative fluorescent microscope images of colocalization of 14 condensate-forming [puncta(+)] IDRs within condensates spanning 105 combinations, including self-colocalization. Merged mEGFP and mCherry images are shown as overlays, with the Hoechst/DNA channel shown in blue. IDRs are listed on both axes, with mEGFP-tagged IDRs on the x-axis and mCherry-tagged IDRs on the y-axis. Each pair was tested once (mEGFP-IDR_x_ + mCherry-IDR_y_), resulting in a half-matrix; empty grids indicate reciprocal combinations that were not tested. Scale bars, 5 *μm*. (**b**) 2D heatmap plot of the same 14 puncta(+) IDRs based on 25 physicochemical features represented as *z*-scores (columns) from groups 1 to 4 from our previous study^30^. The physicochemical feature names are given at the bottom. These are the most discriminatory physicochemical features to distinguish between condensate-positive [puncta(+)] and negative [puncta(-)] IDRs from our previous study^30^. IDR feature values are color-coded in the rows, where red and blue indicate feature enrichment and depletion, respectively, relative to the IDRs in the human proteome (human IDRome), and IDR names are given on the right side. The first column (left) represents experimentally determined condensate localization within cells for individual IDRs (nucleus, blue; cytoplasm, green; or both compartments, orange).

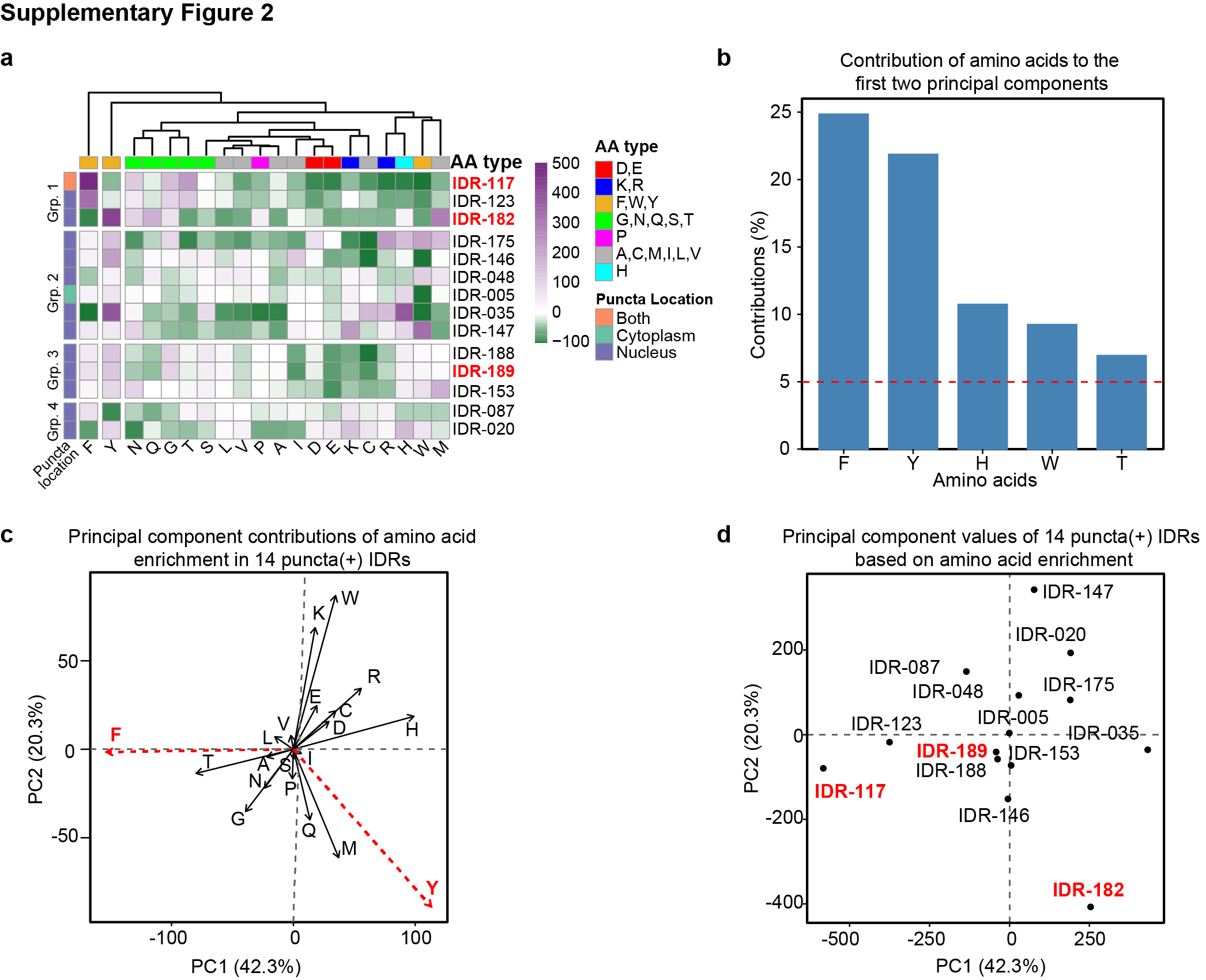

**Fig. S2. Amino-acid enrichment and principal component analyses of condensate-forming IDRs.** (**a**) 2D heatmap plot of amino acid enrichments of 14 condensate-forming IDRs. IDR amino acid enrichment values are color-coded in the rows, where purple and green colors indicate enrichment and depletion, respectively, relative to the average amino acid composition of IDRs in the human proteome (human IDRome), and IDR names are given on the right side. The first column (from the left) represents experimentally determined condensate localization (nucleus, blue; cytoplasm, green; both compartments, orange). Hierarchical clustering of amino acids is shown as a dendrogram at the top, with the corresponding amino acid types indicated in the top horizontal row and one-letter amino acid codes shown at the bottom. IDRs belonging to groups 1-4 are indicated on the left and correspond to the group assignments shown in **Fig. 1a**. IDR-117, IDR-182, and IDR-189 are highlighted in red as they were selected for further investigation. (**b**) Principal component analysis (PCA) of amino acid enrichment values from (**a**), showing the top five amino acids contributing to the first two principal components (PC1 and PC2). Amino acids are indicated by their one-letter codes on the x-axis, and their percentage contributions are shown on the y-axis. (**c**) PCA loading plot showing the contribution of individual amino acids to PC1 and PC2. Arrow direction and length indicate the direction and magnitude of each amino acid’s loading, respectively, and thus its association with the separation of the 14 condensate-forming IDRs. F and Y, the strongest contributors, are highlighted with red dashed arrows. (**d**) PCA score plot of the 14 condensate-forming IDRs based on amino acid enrichment. Each point represents an IDR positioned according to its PC1 and PC2 scores. Consistent with the PCA loadings in (**c**), IDR-117 and IDR-182 occupy opposite regions of the PCA space along the F- and Y-associated directions, whereas IDR-189 lies between these two positions. Percentages of variance explained by PC1 and PC2 are shown in parentheses in panels (**c**) and (**d**).

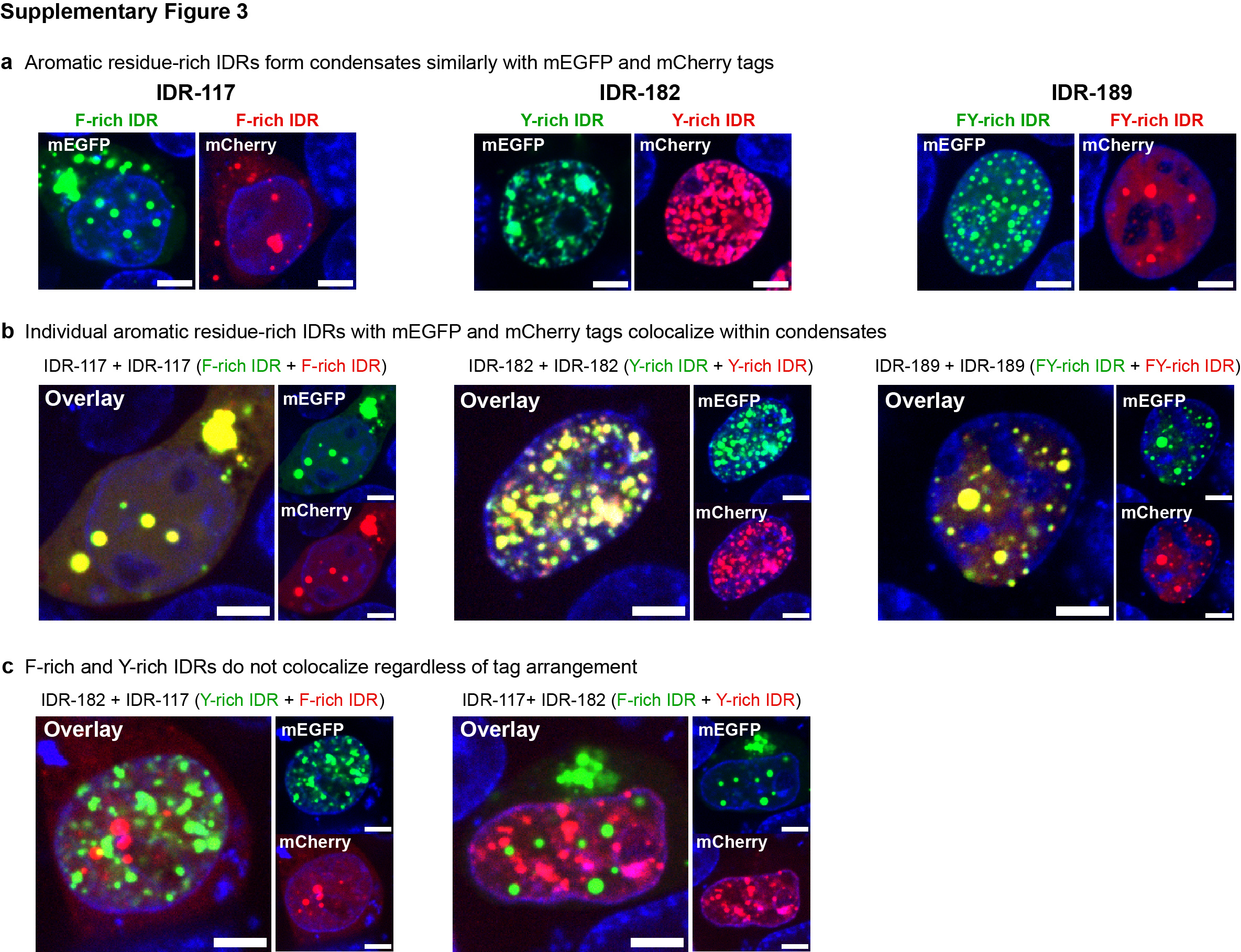

**Fig. S3. Effect of fluorophore labeling on condensate formation and colocalization of aromatic residue-rich IDRs.** (**a**) Representative fluorescence microscopy images of cells expressing F-rich IDR (IDR-117), Y-rich IDR (IDR-182), and FY-rich IDR (IDR-189) fused to either mEGFP or mCherry. (**b**) Representative fluorescence microscopy images of cells co-expressing identical IDRs labeled with mEGFP and mCherry: IDR-117 + IDR-117, IDR-182 + IDR-182, and IDR-189 + IDR-189. **(c)** Representative fluorescence microscopy images showing co-expression of F-rich IDR (IDR-117) and Y-rich IDR (IDR-182) with reciprocal mEGFP/mCherry labeling. For each pair, individual mEGFP and mCherry channels and the merged image are shown as an overlay. DNA (Hoechst, blue) signal is overlaid on all channels and merged images. IDR names are colored according to their fluorescent tags (green, mEGFP; red, mCherry). All scale bars are 5 μm.

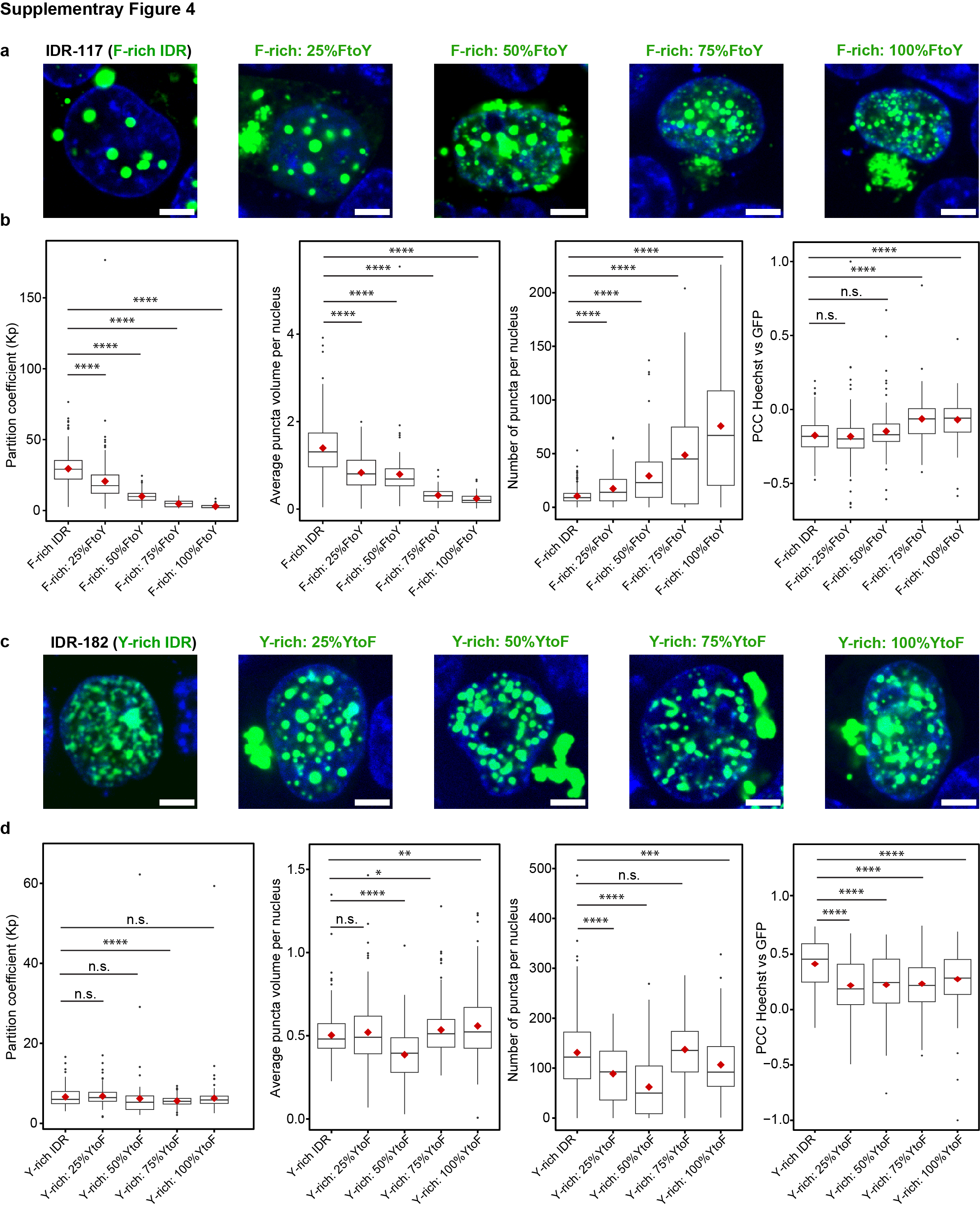

**Fig. S4. Puncta feature analyses of the selected F-rich and Y-rich IDRs and their aromatic swap variants.** (**a**) Representative fluorescence images showing condensate (puncta) formation of the F-rich IDR (IDR-117) variant series, in which increasing fractions of phenylalanine residues were substituted with tyrosine (25, 50, 75, and 100% F to Y). (**b**) Quantification of partition coefficient (Kp), number of puncta per nucleus, mean puncta volume per nucleus, and mEGFP-Hoechst Pearson correlation coefficient (PCC) for the F-rich IDR variant series. (**c**) Representative fluorescence images showing the condensates formed by the Y-rich IDR (IDR-182) variant series, with increasing tyrosine to phenylalanine substitutions (25, 50, 75, and 100% Y to F). (**d**) Quantification of the corresponding puncta features for the Y-rich IDR variant series. In (**a**) and (**c**), IDRs were mEGFP-tagged; the Hoechst/DNA channel is shown in blue and overlaid with the mEGFP signal. Scale bars, 5 μm. In (**b**) and (**d**), data are presented as box plots with the median indicated by a red diamond, boxes representing the interquartile range, whiskers extending to 1.5 × IQR, and individual outliers shown. Statistical significance is indicated as shown; n.s., not significant; * < 0.05; ** < 0.01; *** < 0.001; **** < 0.0001.

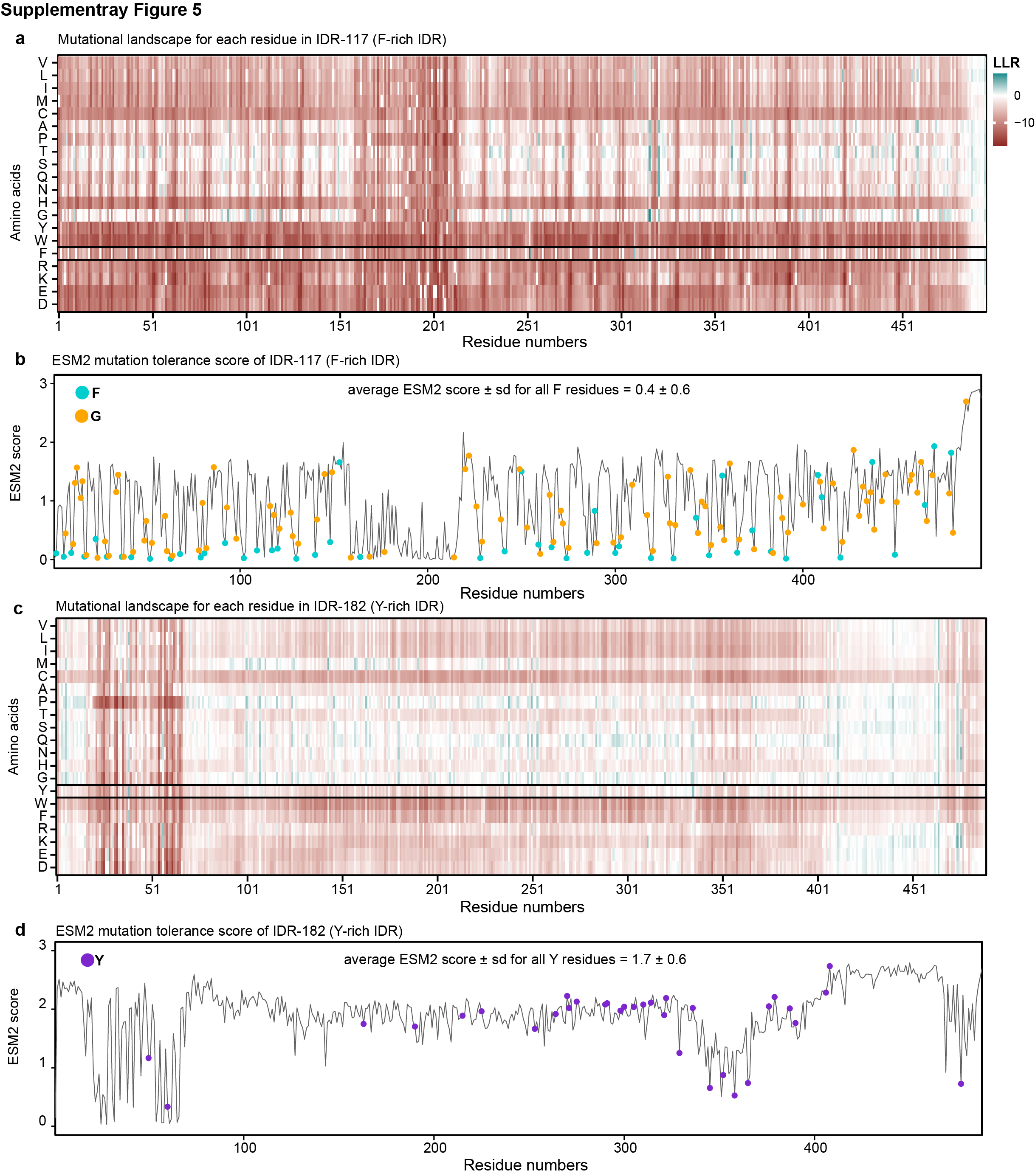

**Fig. S5. Mutation landscape and predicted mutation tolerance of the F-rich and Y-rich IDR using the protein language model ESM-2.** (**a**) Mutation landscape of the F-rich IDR (IDR-117) shown as a 2D heatmap plot, where the colors indicate the log-likelihood ratio (LLR) of each WT residue of the IDR (x-axis) upon mutation to the 20 amino acids (y-axis). (**b**) Residue-level mutation tolerance score (ESM2 score) of IDR-117, computed as Shannon entropy from LLR (see Methods). All the F and G residues are indicated as cyan and orange filled circles, respectively. (**c**) Mutation landscape of Y-rich IDR (IDR-182) from LLR, similar to (**a**). (**d**) Residue-level mutation tolerance score (ESM2 score) of IDR-182. All the Y residues are indicated as purple filled circles. In (**a**) and (**c**), LLR values in dark red and green indicate low and high mutation tolerance, respectively. The black horizontal lines indicate the amino acids F and Y in (**a**) and (**b**), respectively. In (**b**) and (**d**), the mean value of the ESM2 score and the standard deviations are shown for IDR-117 and IDR-182, respectively. See Methods for LLR and Shannon entropy calculations.

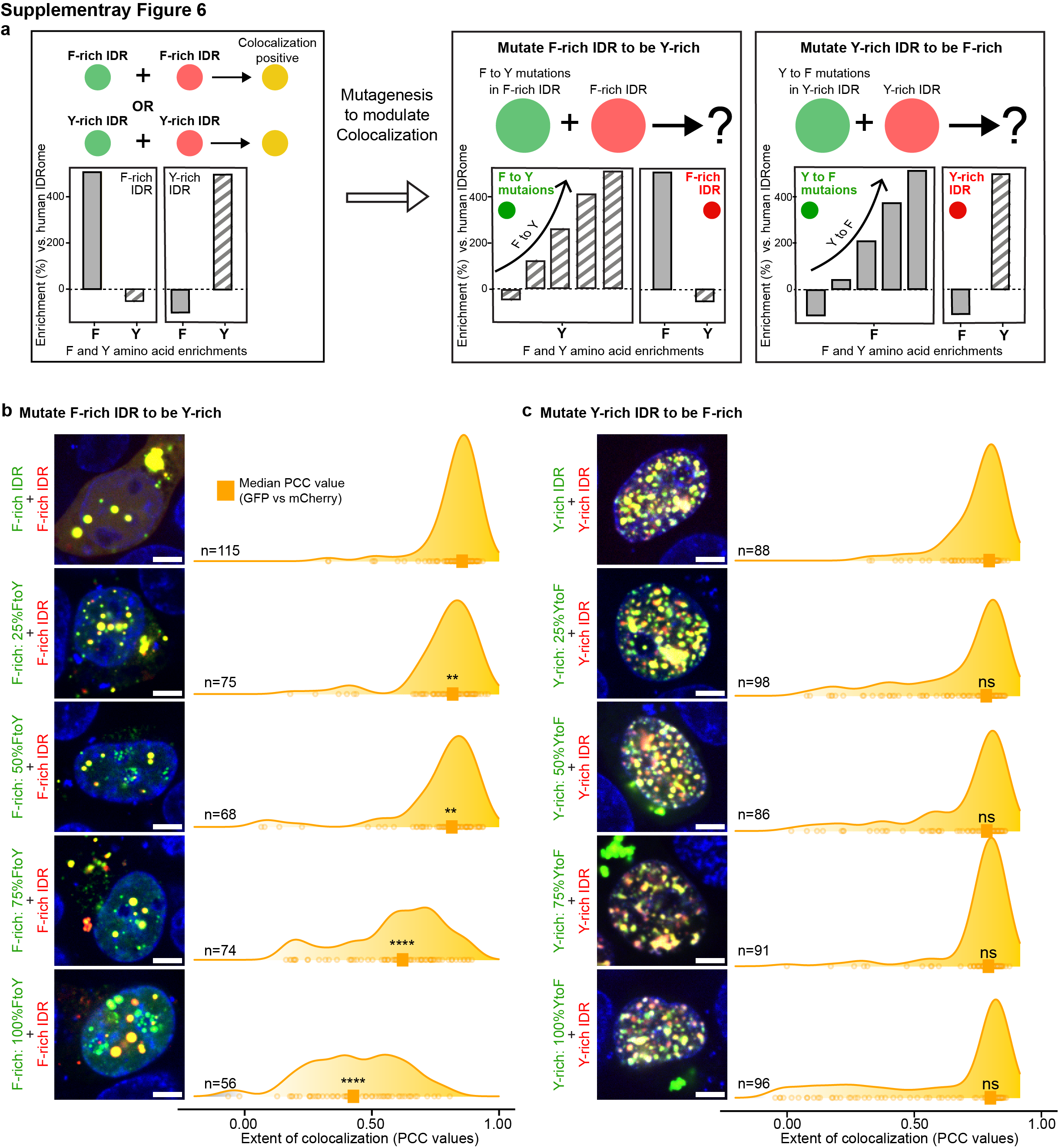

**Fig. S6. Pairwise condensates colocalization behavior of F-rich and Y-rich IDR variants with their respective wild-type IDRs.** (**a**) Experimental strategy for assessing the effects of progressive aromatic residue substitutions on IDR colocalization within condensates. The F-rich IDR (IDR-117) was progressively converted to Y-rich variants by stepwise F to Y substitutions (25, 50, 75, and 100%) and co-expressed with the wild-type F-rich IDR (IDR-117). Conversely, the Y-rich IDR (IDR-182) was progressively converted to F-rich variants by stepwise Y to F substitutions (25, 50, 75, and 100%) and co-expressed with the wild-type Y-rich IDR (IDR-182). (**b**) Representative fluorescence images and ridgeline density plots of Pearson correlation coefficient (PCC) values calculated from mEGFP and mCherry fluorescence intensities in individual cells to quantify colocalization within condensates of F-rich IDR variants with increasing F to Y substitutions (mEGFP-tagged) and the WT F-rich IDR (mCherry-tagged). (**c**) Representative fluorescence images and ridgeline density plots of PCCs in individual cells for Y-rich IDR variants with increasing Y to F substitutions (mEGFP-tagged) co-expressed with the wild-type Y-rich IDR (mCherry-tagged). For fluorescence images in (**b**) and (**c**), merged mEGFP and mCherry images are shown as overlays, with the Hoechst/DNA channel shown in blue. IDR names are colored according to their fluorescent tags (green, mEGFP; red, mCherry). All scale bars are 5 μm. Orange boxes indicate median PCC values for all cells for a given IDR pair, and circles indicate PCC values for individual cells. n represents the number of cells analyzed. Statistical significance is indicated as follows: n.s., not significant; ** < 0.01; **** < 0.0001.

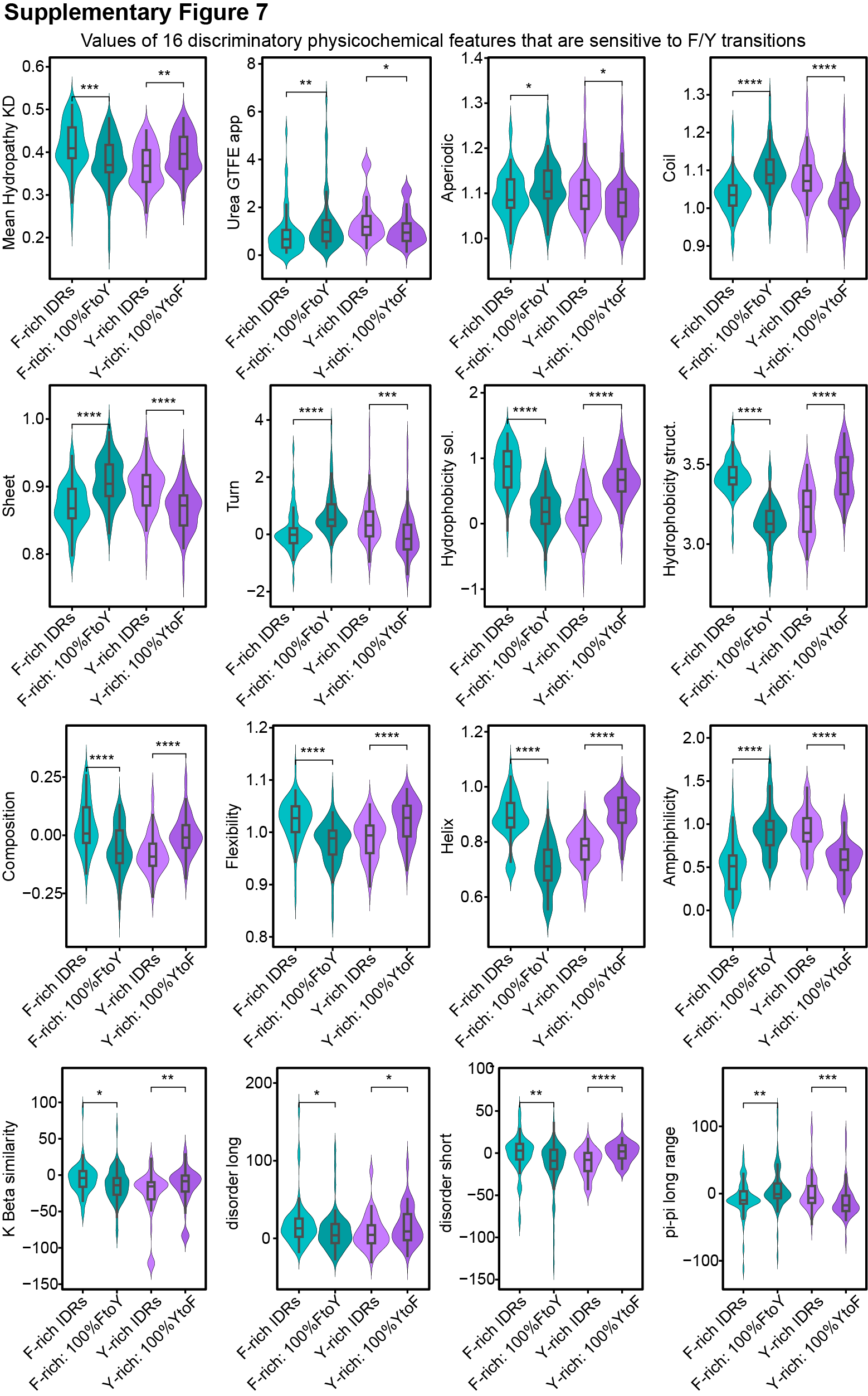

**Fig. S7. Selected physicochemical features sensitive to reciprocal F/Y substitutions in F-rich and Y-rich IDRs.** Combined violin and box plots showing the distribution, medians, and interquartile ranges of 16 physicochemical features sensitive to F/Y substitutions across 63 F-rich IDRs (cyan) and 60 Y-rich IDRs (purple) from the human IDRome, together with their corresponding reciprocal variants generated by replacing 100% of F with Y (dark cyan) or 100% of Y with F (dark purple). Two features from SAK, 10 features from AAindex, and four features from LLPhyScore were selected based on statistical significance (p-value ≤ 0.05) (see Methods). The pairwise statistical significance was obtained using a two-sided Wilcoxon rank-sum test (* < 0.05; ** < 0.01; *** < 0.001; **** < 0.0001).

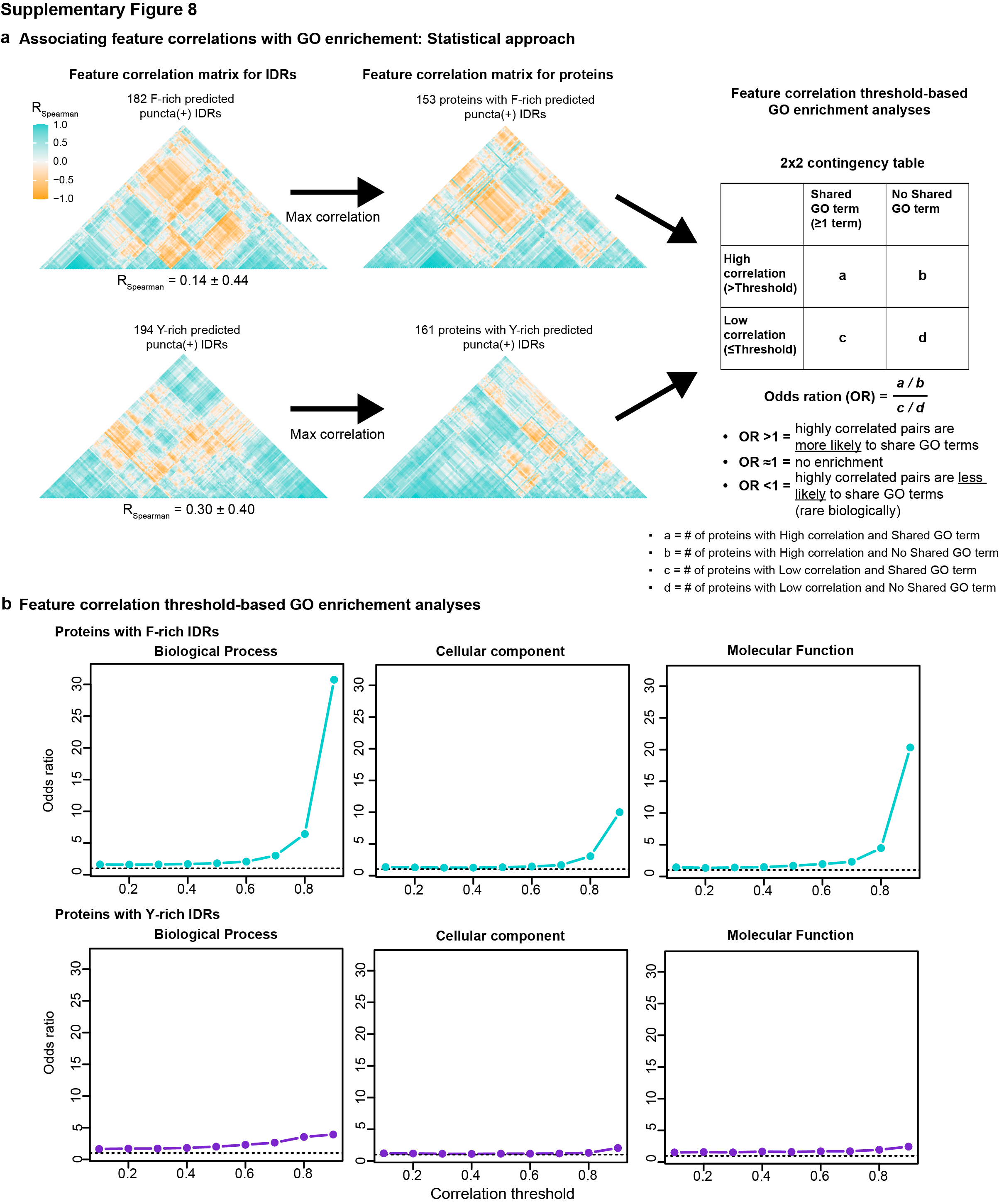

**Fig. S8. Associating feature correlation with biological function.** (**a**) Feature correlation matrix of 182 F-rich predicted puncta(+) IDRs (top left) and 153 proteins containing these F-rich predicted puncta(+) IDRs (top middle), respectively. Feature correlation matrix of 194 Y-rich predicted puncta(+) IDRs (bottom left) and 161 proteins containing these Y-rich predicted puncta(+) IDRs (bottom middle), respectively. Schematic of a 2-by-2 contingency table for correlation threshold-based Gene Ontology (GO) enrichment analyses to compute odds ratio (OR) from shared vs. no shared GO terms (right). The color bar indicates the Spearman correlation value, where 1 (blue) and -1 (orange) represent perfect positive and negative correlation between the pairwise IDR features, respectively. On the other hand, 0 (white) represents no correlation between the pairwise IDR features. The maximum feature correlation value was used to convert the pairwise IDR feature correlation matrix to a pairwise protein correlation matrix when multiple F-rich (or Y-rich) predicted puncta(+) IDRs were identified in the same protein. (**b**) Feature correlation threshold-based GO enrichment analyses of proteins with F-rich (top) and Y-rich (bottom) predicted puncta(+) IDRs, respectively. Odds ratios (y-axis) were computed using correlation threshold values (x-axis) from 0.1 to 0.9 with a step size of 0.1 using a 2-by-2 contingency table in (a) for GO biological process, cellular component, and molecular function terms for proteins with F-rich (cyan) or Y-rich (purple) predicted puncta(+) IDRs. All odds ratios were statistically significant (p < 0.05).
